# Galectin-9Δ5 links breast cancer radioresistance to immunosuppressive microenvironment

**DOI:** 10.64898/2026.12.09.772237

**Authors:** Nour Kotaich, Manon De Boni, Lucille Cartier, Chaimaa Laassili, Mohamed Bangoura, Paola Chapuis, Rémi Fournet, Célia Maquin, Sofian Guendouzen, Philippe Guilbert, Armand Bensusan, Stéphane Vignot, Sébastien Le Jan, Arnaud Pommier, Olivier Piot, Aurélie Trussardi-Régnier, Yacine Merrouche, Stéphane Potteaux

## Abstract

Radiotherapy is a cornerstone of breast cancer treatment, yet the mechanisms by which tumors adapt to irradiation and reshape their microenvironment remain elusive. Here, we uncover Gal-9Δ5, the dominant splice isoform of galectin-9 (Gal-9), as a key molecular link between radioresistance and immune evasion. Cross-cohort analyses of public datasets showed *LGALS9* is upregulated in aggressive breast tumors, with Gal-9Δ5 as the predominant isoform. Radiotherapy further amplified *LGALS9Δ5*, via exon 5-skipping. *In vitro*, irradiation elevates Gal-9Δ5 in breast cancer cells, a response attenuated by miR-194-3p. Loss of Gal-9 compromised tumor survival, while radioresistant sublines produced Gal-9Δ5, particularly in initially radiosensitive MCF-7 cells, and protect nearby cancer cells via paracrine signaling. Conditioned media from Gal-9Δ5 overexpressing MCF-7 cells reprogramed patient-derived tumorospheres, inducing immunoregulatory and mesenchymal transcriptional programs. Together, these findings position Gal-9Δ5 as a mechanistic driver of breast cancer progression, linking radiotherapy-induced stress to tumor microenvironment remodeling and therapy evasion.

**Graphical Abstract:** 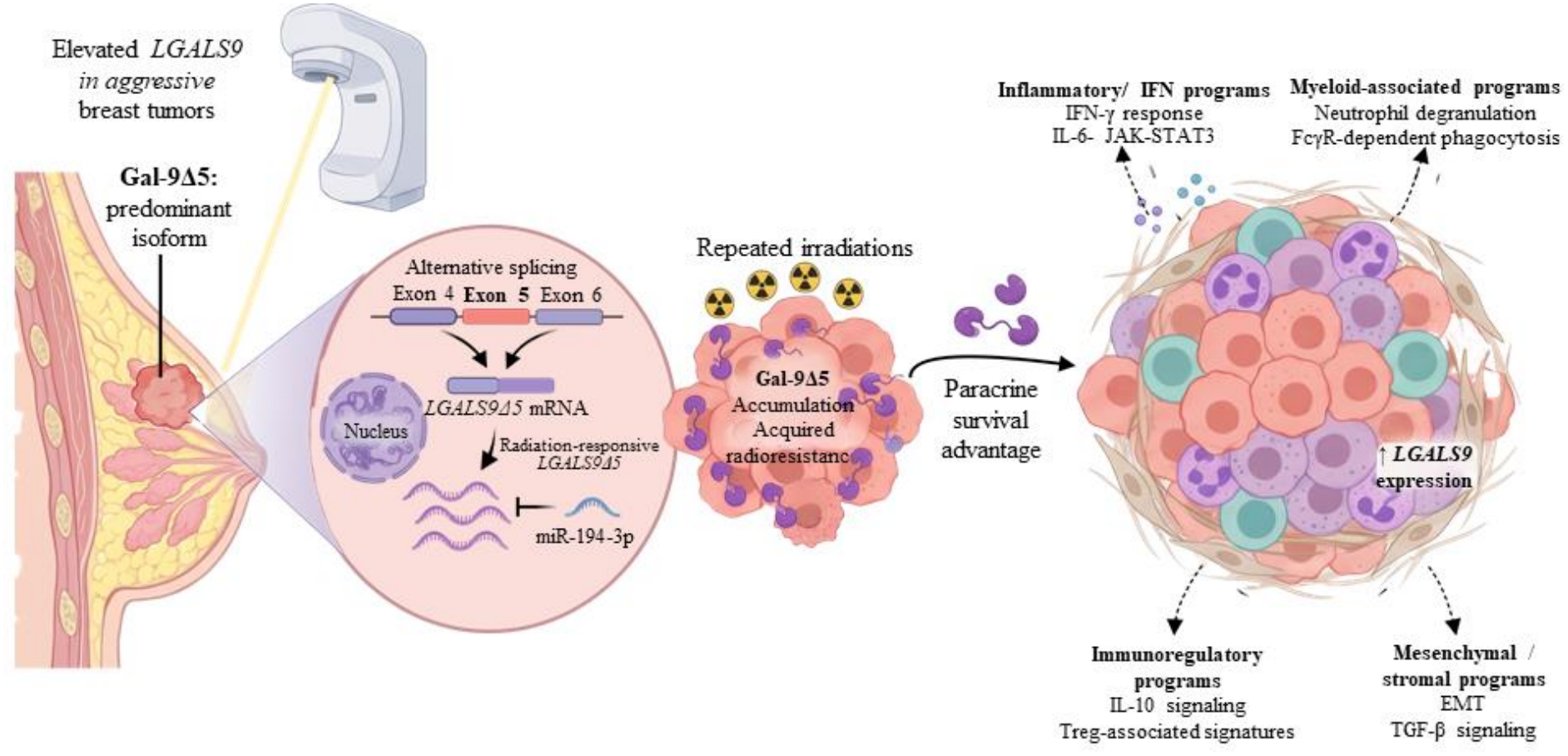

## Introduction

Breast cancer is a biologically and clinically heterogeneous disease, exhibiting substantial interpatient, intertumoral, and intratumoral heterogeneity (1). Radiotherapy is an established modality of locoregional breast cancer management, yet intrinsic and acquired radioresistance can limit tumor cell eradication and favor persistence of residual disease (2,3). Radioresistance is driven by coordinated tumor-intrinsic adaptive programs, including enhanced DNA damage repair, redox and metabolic rewiring, deregulated cell death pathways, stemness acquisition, and epithelial–mesenchymal plasticity (2–4). Beyond these intrinsic mechanisms, irradiation can profoundly reshape tumor–immune interactions. Tumor cells may acquire immunomodulatory properties through altered expression of immune checkpoints and inflammatory mediators, including cytokines and chemokines, thereby impairing effective antitumor immune responses (5,6). These interconnected processes highlight the importance of understanding how radiation-induced tumor-cell adaptation contributes to the establishment and maintenance of an immunosuppressive microenvironment and residual disease.

Galectin-9 (Gal-9), encoded by the *LGALS9* gene, is a tandem-repeat β-galactoside-binding lectin that has emerged as an important regulator of cancer progression and tumor–immune interactions. Through its intracellular functions, glycosylation-dependent interactions at the cell surface and extracellular immunomodulatory activities, Gal-9 can influence malignant cell behavior and immune-cell functions (7–9). Gal-9 is recognized in oncology for its dual, context-dependent roles: in some settings, it promotes tumor progression through immunosuppressive mechanisms, whereas in others, it exerts tumor-suppressive effects via chemoattraction of effector immune cells (10,11). Our previous work identified Gal-9 as a dynamic radiation-responsive biomarker in triple-negative breast cancer (TNBC) underscoring its significance as a therapeutic target for immunotherapy (12). More recently, studies have linked radiation-induced Gal-9 to immune evasion in the post-radiotherapy tumor microenvironment (13), but substantial knowledge gaps persist. In particular, little is known about the regulation of expression and function of *LGALS9* in tumor cells. While irradiation can directly activate intrinsic DNA-sensing pathways such as STING–type I interferon (IFN I) signaling in solid tumors (13), thereby upregulating inflammatory cytokines and *LGALS9*, the molecular determinants governing its expression in cancer cells remains incompletely understood.

Alternative splicing provides an additional layer of regulation that may contribute to the functional diversity of Gal-9. *LGALS9* undergoes alternative splicing involving exons 5, 6 and 10, generating several structurally distinct variants, including the exon-5-skipped *LGALS9Δ5* transcript encoding Gal-9Δ5 or Gal-9 medium (Gal-9M) (14). These variants differ in their structural organization and may therefore exhibit distinct biological properties. *LGALS9* splice-variant biology remains poorly characterized, with limited knowledge of isoform abundance, functional properties and regulatory mechanisms across tumor contexts (14–16). Evidence from other immune-regulatory molecules, including alternatively spliced PD-L1 variants, further illustrates how isoform-specific expression may influence biomarker interpretation and the understanding of tumor–immune interactions (17). In particular, it remains unknown whether irradiation differentially regulates *LGALS9* splice variants and whether individual isoforms contribute distinctively to cancer-cell adaptation and immune modulation.

Here, we sought to determine whether Gal-9 isoforms represent a radiation-responsive bridge linking breast cancer radioresistance to microenvironmental remodeling. We first defined the *LGALS9* splice-isoform landscape in human breast tissues and examined its modulation by radiotherapy at transcriptional and post-transcriptional levels. We identified Gal-9Δ5 as the dominant splice isoform of Gal-9 expression in breast cancer cells subjected to acute or repeated fractionated irradiation. Using complementary loss-and gain-of function approaches, we highlighted the functional contribution of Gal-9Δ5 in cancer cell adaptation to ionizing radiation. Finally, using patient-derived breast tumorospheres, we explored the impact of tumor-cell-derived Gal-9Δ5 on the immune microenvironment and its potential to promote an immunosuppressive phenotype. Together, our findings uncover an isoform-specific dimension of radiation-responsive Gal-9 biology and identify Gal-9Δ5 as a potential link between breast cancer radioresistance and radiation-induced immune microenvironment remodeling.

## Methods

### Analysis of public breast cancer datasets

Total *LGALS9* expression was analyzed in TCGA-BRCA primary breast tumors (n = 1,097) and normal breast tissues (n = 114) using log₂-transformed normalized RNA-seq counts (log₂(normalized counts + 1)). In METABRIC, log₂-transformed normalized microarray intensities were compared according to estrogen receptor status (ER-positive, n = 1,506; ER-negative, n = 474), molecular subtype (luminal A, n = 700; luminal B, n = 475; HER2-enriched, n = 224; basal-like, n = 209; claudin-low, n = 218) and histological grade (grade 1, n = 169; grade 2, n = 771; grade 3, n = 952).

Radiotherapy-associated changes in *LGALS9* were assessed using GSE65505 (Affymetrix Human Transcriptome Array 2.0; GPL17586), a study of preoperative single-dose breast irradiation. Paired tumor samples from 26 patients were included. Total *LGALS9* expression and the exon 4–6 junction signal (probe set JUC17002153.hg.1) were compared before and after irradiation within patients using two-sided Wilcoxon matched-pairs signed-rank tests. The junction signal was used as a proxy for transcripts lacking exon 5 but retaining exon 6, rather than as an isoform-specific measurement of *LGALS9Δ5* or a direct estimate of the percentage of exon skipping.

### Human breast tissue specimens

Human breast tissues were obtained from the Biological Resource Center of Institut Godinot (Reims, France). Participants provided informed consent and signed a non-opposition form before inclusion. The study was approved by the local ethics committee of the Biological Resource Center of Institut Godinot (approval no. 170551/1371F).

Formalin-fixed, paraffin-embedded (FFPE) breast specimens were used to assess total *LGALS9* expression and splice isoform distribution. Total *LGALS9* expression was measured in 38 breast tumors and 10 tumor-adjacent non-tumoral breast tissues. Isoform-level analyses comprised 19 luminal tumors, nine triple-negative breast cancers (TNBC) and 10 non-tumoral breast tissue. Clinicopathological characteristics of the FFPE specimens and the five fresh tumors used to establish tumorospheres are provided in Supplementary Tables 2 and 1, respectively.

### Cell lines and culture conditions

The human breast cancer cell lines MDA-MB-231 (ATCC HTB-26) and MCF-7 (ATCC HTB-22), together with the human monocytic cell line THP-1 (ATCC TIB-202), were obtained from the American Type Culture Collection (ATCC). MDA-MB-231 cells were maintained in high-glucose DMEM containing stable glutamine (Grosseron, cat. no. 153043) supplemented with 10% fetal calf serum (Dutscher, cat. no. SV30160.03T). MCF-7 cells were cultured in RPMI-1640 containing stable glutamine (Grosseron, cat. no. 153082) supplemented with 10% fetal calf serum and 0.1% insulin (Sigma-Aldrich, cat. no. I9278-5ML). THP-1 cells were maintained in RPMI-1640 supplemented with 10% fetal calf serum and 0.05 mM 2-mercaptoethanol (Thermo Fisher Scientific, cat. no. 31350010). Cells were cultured at 37 °C in a humidified atmosphere containing 5% CO₂. All cell lines were routinely tested for mycoplasma contamination and authenticated according to the supplier’s recommendations.

### Cell irradiation

Irradiation experiments were performed at the Department of Radiation Oncology, Institut Godinot (Reims, France), using an Elekta SYNERGY linear accelerator delivering 6-MV photon beams at a dose rate of 515 monitor units (MU) min⁻¹, corresponding to approximately 5 Gy min⁻¹. Culture plates were positioned on six polymethyl methacrylate buildup plates at a source-to-cell distance of 100 cm within a 28 × 15 cm irradiation field. For acute irradiation experiments, adherent cells used for molecular analyses were seeded at 2.5 × 10⁵ cells per well in 6-well plates the day before irradiation and exposed to a single dose of 10 Gy. Culture medium was replaced immediately after irradiation, and cells were maintained under standard culture conditions until the indicated experimental endpoints.

### RNA extraction and RT–qPCR

Total RNA was extracted from cultured cells using the Maxwell RSC simplyRNA Cells Kit (Promega, cat. no. AS1390) and from formalin-fixed paraffin-embedded (FFPE) breast tissue specimens using the Maxwell RSC RNA FFPE Kit (Promega, cat. no. AS1440), according to the manufacturer’s instructions. For FFPE samples, ten consecutive 5-µm sections were collected from each tissue block before RNA isolation. RNA concentration and purity were assessed using a NanoDrop spectrophotometer (Thermo Fisher Scientific). First-strand cDNA was synthesized from up to 1 µg of total RNA using the Maxima First Strand cDNA Synthesis Kit for RT–qPCR with dsDNase (Thermo Fisher Scientific, cat. no. K1672), according to the manufacturer’s instructions. cDNA was diluted 1:20 before quantitative PCR. RT–qPCR was performed using Power SYBR Green PCR Master Mix (Thermo Fisher Scientific, cat. no. 4367659) on an Applied Biosystems 7500 Fast Real-Time PCR System. Reactions were performed in a final volume of 20 µl containing 1× SYBR Green Master Mix, 0.5 µM of each primer and 4 µl of diluted cDNA. All reactions were run in technical triplicate. Cycling conditions consisted of 50 °C for 2 min and 95 °C for 10 min, followed by 40 cycles of 95 °C for 15 s and 60 °C for 1 min. Amplification specificity was verified by melting-curve analysis. Primer sets were designed to quantify total *LGALS9* and seven splice isoforms: full-length (FL), Δ5, Δ5/6, Δ5/10, Δ5/6/10, Δ6 and Δ6/10. GAPDH was used as the reference gene. Primer sequences are provided in Supplementary Table 5. For tissue-level and basal expression analyses, normalized expression was calculated as 2−ΔCt, where ΔCt represents the difference between the target and GAPDH Ct values. For irradiation, silencing, miRNA mimic, radioresistance and Gal-9Δ5 overexpression experiments, relative changes in gene expression were calculated using the 2−ΔΔCt method relative to the indicated control condition, which was set to 1. Relative isoform signals were calculated within each sample by dividing the 2−ΔCt value of each isoform by the sum of the 2−ΔCt values of the seven assayed isoforms and multiplying by 100. These values represent relative qPCR-derived signals rather than directly measured molar transcript fractions. The primer design is shown in Supplementary Fig. 1: forward primers targeted exon junctions 5–6 (F1), 4–6 (F2), 4–7 (F3) or 5–7 (F4), and reverse primers targeted exon 10 (R1) or the exon 9–11 junction (R2). The total *LGALS9* assay targeted exons 2 and 3.

### Immunoblotting

Cells were lysed in RIPA buffer (Thermo Fisher Scientific, cat. no. 89900) supplemented with EDTA-free protease inhibitor cocktail (Thermo Fisher Scientific, cat. no. 87785). Lysates were clarified by centrifugation at 14,000 rpm for 20 min at 4 °C, and protein concentrations were determined using the Pierce Rapid Gold BCA Protein Assay Kit (Thermo Fisher Scientific, cat. no. A53225). For irradiation, siRNA and miRNA mimic experiments, cells were collected 72 h after irradiation or at the indicated experimental endpoint. Equal amounts of cellular protein (60 µg) were separated on Bolt 4–12% Bis-Tris precast gels (Thermo Fisher Scientific, cat. no. NW04122BOX) and transferred onto PVDF membranes using the iBlot 2 Dry Blotting System (Thermo Fisher Scientific). Membranes were blocked with SuperBlock Blocking Buffer in PBS (Thermo Fisher Scientific, cat. no. 37515) and incubated overnight at 4 °C with rabbit primary antibodies against Gal-9 (clone D9R4A, Cell Signaling Technology, cat. no. 54330S, RRID:AB_2799456, 1:1000) or β-actin (clone 13E5, Cell Signaling Technology, cat. no. 4970S, 1:1000). Membranes were subsequently incubated with HRP-conjugated anti-rabbit IgG (Cell Signaling Technology, cat. no. 7074S, 1:3000). Antibody details are provided in Supplementary Table 6. For analysis of extracellular Gal-9Δ5, conditioned media from stable control and Gal-9Δ5-expressing MCF-7 cells were collected as described below. Briefly, 1 × 10⁶ cells were seeded per well in 6-well plates and cultured for 24 h. Supernatants were collected, centrifuged to remove cellular debris and passed through 0.2-µm filters. A fixed volume of 39 µl of conditioned medium was loaded per lane and analyzed in parallel with matched cell lysates. Gal-9 immunoblotting was used to detect the ∼34.5-kDa Gal-9Δ5 species in cell lysates and conditioned media. In THP-1 lysates, lower-molecular-weight immunoreactive species (∼20 and ∼14.5 kDa) were also examined (Supplementary Fig. 2b). β-actin was used as a loading control for cell lysates only. Immunoreactive signals were detected using SuperSignal West Atto Ultimate Sensitivity Substrate (Thermo Fisher Scientific, cat. no. A38555) or Pierce ECL Plus Western Blotting Substrate (Thermo Fisher Scientific, cat. no. 32132) and acquired using an iBright Imaging System. For comparison of parental and radioresistant cells, band intensities were background-corrected, normalized to β-actin and expressed relative to the corresponding parental CTRL condition. Densitometric values shown in Fig. 3e were derived from the representative immunoblot and were used descriptively.

### STING immunofluorescence

MCF-7 and MDA-MB-231 cells were seeded at 5 × 10³ cells per well on fibronectin-coated coverslips (Sigma-Aldrich) and exposed to 0 or 10 Gy 24 h later. At 72 h post-irradiation, cells were fixed with 4% paraformaldehyde for 15 min, permeabilized with 0.5% Triton X-100 for 10 min and blocked with 5% bovine serum albumin (BSA) for 45 min. Cells were incubated overnight at 4 °C with a primary anti-STING antibody (1:100 Anti-STING antibody [EPR13130-55]), washed three times with PBS and incubated with the corresponding fluorescent secondary antibody () for 1 h at room temperature. After washing, nuclei were counterstained with DAPI (2.5 µg ml⁻¹; Biotium) for 3 min, and coverslips were mounted using Immu-Mount (Thermo Fisher Scientific). Fluorescence images were acquired using a fluorescence microscope.

### Identification of candidate *LGALS9*-targeting miRNAs

Putative *LGALS9*-targeting miRNAs predicted by TargetScanHuman v8.022,23 (n = 312) were intersected with miRNAs reported as upregulated in breast tumors relative to normal breast tissue in OncomiR24 (TCGA-BRCA; n = 284). Of the 18 overlapping candidates, eight were retained based on canonical 8mer or 7mer-m8 seed matches in the *LGALS9* 3′ untranslated region (UTR). Associations between candidate miRNA expression and Gal-9 protein abundance were examined in LinkedOmics25 using Pearson correlation analysis (n = 61 samples). The correlation analysis included the hsa-miR-194-1 and hsa-miR-194-2 precursor loci and hsa-miR-296, hsa-miR-940, hsa-miR-324, hsa-miR-185, hsa-miR-3913-1 and hsa-miR-671. An inverse association with nominal P < 0.05 was used to prioritize candidates. miR-194-3p was selected for subsequent mimic transfection based on the predicted target site and inverse associations observed for the miR-194 precursor loci. The predicted 7mer-m8 binding site was located at positions 476–482 of the *LGALS9* 3′ UTR. Candidate prioritization was exploratory; the precursor-locus correlations do not resolve mature miR-194-3p-specific expression.

### miRNA mimic transfection

MDA-MB-231 and MCF-7 cells were transfected with a synthetic hsa-miR-194-3p miRCURY LNA miRNA Mimic (Qiagen, cat. no. 339173, product no. YM00473470-ADA) or the corresponding Negative Control miRCURY LNA miRNA Mimic (Qiagen, cat. no. 339173, product no. YM00479902-ADA). Transfections were performed in Opti-MEM reduced-serum medium (Thermo Fisher Scientific, cat. no. 31985070) using Lipofectamine RNAiMAX (Thermo Fisher Scientific, cat. no. 13778075) at a final mimic concentration of 25 nM. Cells were transfected 24 h before irradiation and subsequently exposed to 0 or 10 Gy. Cells were harvested 72 h after irradiation for molecular analyses. *LGALS9Δ5* and full-length transcript levels were quantified by RT–qPCR, and Gal-9 protein expression was assessed by western blotting. Expression values were normalized to the non-irradiated negative-control mimic condition.

### siRNA-mediated *LGALS9* silencing

Transient *LGALS9* silencing was performed in MDA-MB-231 cells by reverse transfection using a pool of four FlexiTube siRNAs targeting *LGALS9* (Qiagen) and Lipofectamine RNAiMAX (Thermo Fisher Scientific, cat. no. 13778075). siRNA–lipid complexes were prepared in Opti-MEM reduced-serum medium (Thermo Fisher Scientific, cat. no. 31985070) at a final siRNA concentration of 50 nM and incubated for 20 min at room temperature before cell seeding. The individual siRNA sequences and catalog numbers are provided in Supplementary Table 3. AllStars Negative Control siRNA (siAS; Qiagen, cat. no. 1027280) was used as a non-targeting control. AllStars Hs Cell Death Control siRNA (siCD; Qiagen, cat. no. 1027298) served as a positive control for siRNA-induced cell death. For molecular analyses, cells were seeded at 2.5 × 10⁵ cells per well in 6-well plates. For live-cell imaging, 5 × 10³ cells per well were seeded in 96-well plates. Cells were transfected 24 h before irradiation and exposed to 0 or 10 Gy the following day. *LGALS9* silencing was assessed 72 h after irradiation by RT–qPCR and western blotting. Cell expansion and cytotoxicity were monitored for up to 5 days after irradiation using IncuCyte live-cell imaging.

### Generation of radioresistant cell populations

MDA-MB-231 and MCF-7 cells were seeded at 2 × 10⁶ cells in 175-cm² tissue-culture flasks and irradiated with 2 Gy once weekly for 16 consecutive weeks (cumulative dose, 32 Gy). Cells were allowed to recover and expand between fractions, and culture medium was renewed after each exposure. Samples were collected after five (10 Gy cumulative) and 16 (32 Gy cumulative) fractions for molecular characterization. Populations obtained after 16 fractions were used for subsequent analyses and are referred to as radioresistant (RR) derivatives. The response of parental and RR MDA-MB-231 populations to a single 10 Gy exposure was evaluated using live-cell imaging.

### Live-cell imaging

Cell expansion and cytotoxicity were monitored using an IncuCyte S3 Live-Cell Analysis System (Sartorius). Cells were seeded at 5 × 10³ cells per well in 96-well tissue-culture-treated plates (Sarstedt, cat. no. 83.3924). IncuCyte Cytotox Green Reagent (Sartorius, cat. no. 4633) was added at the time of seeding at a final concentration of 250 nM. Where indicated, cells were exposed to 10 Gy 24 h after seeding. For *LGALS9* silencing experiments, reverse transfection and cell seeding were performed simultaneously as described above. Phase-contrast and green-fluorescence images were acquired every 4 h for 5 days under standard culture conditions. Cell expansion was quantified as phase area confluence. For kinetic plots in Fig. 3b, confluence was normalized to the first acquisition (day 0). Cytotoxicity was assessed from Cytotox Green-positive area relative to phase area. Where indicated, values were normalized to the corresponding value at the first acquisition time point. Experimental conditions were analyzed in technical triplicates. Image acquisition and quantification were performed using the IncuCyte integrated analysis software (version 2025B; Sartorius). For the siRNA experiments (Fig. 3b), area under the curve (AUC) was calculated for each of four independent experiments and used for statistical comparisons. Representative merged phase-contrast and green-fluorescence images were obtained on day 5 (Supplementary Fig. 3b). Parental and RR MDA-MB-231 cells were compared using day-5 confluence and relative cytotoxicity (Supplementary Fig. 3g; three independent experiments).

### Raman microspectroscopy

Parental control (CTRL) and established radioresistant (RR) MDA-MB-231 and MCF-7 cells were analyzed by Raman microspectroscopy. Cells were fixed in 4% paraformaldehyde for 20–30 min at room temperature, washed three times with DPBS and once with distilled water, and stored in DPBS until analysis. Before acquisition, cell suspensions were centrifuged for 5 min at 100 × g, resuspended in 0.9% NaCl and deposited as ∼0.5-µl droplets onto CaF₂ slides. Raman spectra were acquired using a Horiba XploRA spectrometer coupled to an Olympus BX51 microscope with a water-immersion objective. The instrument was calibrated before each acquisition session using the 520.7-cm⁻¹ Raman band of silicon. Single-cell spectra were collected using a 532-nm excitation wavelength, a 1200 grooves mm⁻¹ diffraction grating and a spectral range of 800–1800 cm⁻¹. Two accumulations were recorded per spectrum. Acquisition time was 30 s for MDA-MB-231 cells and 20 s for MCF-7 cells. Twenty spectra were acquired per condition using LabSpec 6 software (Horiba). Spectral preprocessing and multivariate analyses were performed in Python 3.13.3. Baseline correction was applied using the asymmetric least-squares algorithm implemented in the pybaselines package, followed by maximum-intensity normalization. Spectra with aberrant profiles or insufficient signal-to-noise ratio were excluded before analysis. Mean preprocessed spectra were generated for visualization. Principal component analysis was performed using scikit-learn to assess spectral variability and the distribution of CTRL and RR samples. Score plots and corresponding loadings were examined to identify spectral features contributing to group separation.

### Conditioned-medium transfer and Gal-9 neutralization

Conditioned media were generated from parental control (CTRL) and established radioresistant (RR) MCF-7 cells. Cells were seeded at 1 × 10⁶ cells per well in 6-well plates and cultured for 24 h. Supernatants were then collected, centrifuged to remove cellular debris and passed through 0.2-µm filters before use. Parental MCF-7 recipient cells were seeded at 5 × 10³ cells per well in 96-well plates. IncuCyte Cytotox Green Reagent (Sartorius, cat. no. 4633) was added at the time of cell seeding at a final concentration of 250 nM. Cells were subsequently exposed to conditioned medium from CTRL or RR MCF-7 cells. To assess the contribution of extracellular Gal-9, conditioned media were applied in the presence or absence of a neutralizing anti-Gal-9 monoclonal antibody (clone 9S2-1; Sigma-Aldrich, cat. no. MABT834) at a 1:1000 dilution. Cytotoxicity was monitored for 5 days using an IncuCyte live-cell imaging system. Cytotox Green area was normalized to phase area and to the corresponding value at day 0. AUC values for individual experiments were used for statistical comparisons, as specified in the figure legend. Three independent experiments were reported.

### Generation of Gal-9Δ5-overexpressing MCF-7 cells

Stable Gal-9Δ5-expressing MCF-7 cells were generated by lentiviral transduction using recombinant lentiviral particles produced by VectorBuilder. The Gal-9Δ5 construct encoded human *LGALS9Δ5* fused to a C-terminal HA tag under the control of a CMV promoter and included EGFP and puromycin resistance markers. A control vector containing an ORF stuffer and carrying the same backbone was used as control (VectorBuilder identifiers VB251224-1139atd and VB260105-1863gge for Gal-9Δ5 and control, respectively; Supplementary Fig. 4a). Vector identifiers and construct details are provided in Supplementary Table 4. MCF-7 cells were seeded at 2.5 × 10⁵ cells per well in 6-well plates 24 h before transduction. Lentiviral transduction was performed at a multiplicity of infection of 5 in the presence of 8 µg ml⁻¹ polybrene in a final volume of 1 ml per well. Forty-eight hours after transduction, the culture medium was replaced and stable populations were selected with 3 µg ml⁻¹ puromycin dihydrochloride (Sigma-Aldrich, cat. no. P8833-10MG). The selection concentration was established by exposing MCF-7 cells to 0–9 µg ml⁻¹ puromycin and monitoring Cytotox Green-positive area normalized to phase area for 5 days (three independent experiments; Supplementary Fig. 4b). EGFP fluorescence was used to identify transduced cells during selection with 3 µg ml⁻¹ puromycin (Supplementary Fig. 4c). Surviving cells were expanded and subsequently maintained under periodic puromycin selection. Stable Gal-9Δ5 expression was assessed by RT–qPCR and immunoblotting.

### Patient-derived tumorosphere cultures and treatment

Fresh breast tumor specimens were processed within 45 min of surgical excision. Tumors were mechanically and enzymatically dissociated using the Tumor Dissociation Kit (Miltenyi Biotec, cat. no. 130-095-929). Cell suspensions were filtered through 100-µm cell strainers (Greiner Bio-One, cat. no. 542100), and residual erythrocytes were removed when required using Red Blood Cell Lysis Buffer (Roche, cat. no. 11814389001). Dissociated cells were resuspended in DMEM/F12 (Biosera, cat. no. 153035) supplemented with 20% fetal calf serum (Dutscher, cat. no. SV30160.03T), 1% penicillin–streptomycin (Gibco, cat. no. 11548876), 1× B27 supplement (Gibco, cat. no. 17504044), 1.25 mM N-acetyl-L-cysteine (Sigma-Aldrich, cat. no. A9165) and 50 ng ml⁻¹ recombinant human EGF (R&D Systems, cat. no. AFL236). Cells were seeded at 2 × 10⁴ cells per well in 96-well round-bottom cell-repellent plates (Greiner Bio-One, cat. no. 650970) and maintained at 37 °C in a humidified atmosphere containing 5% CO₂. Fresh medium was added after 3 days and subsequently renewed twice weekly. Tumorospheres generated from five independent breast tumor specimens were used for downstream transcriptomic experiments. Clinicopathological characteristics of these tumors are provided in Supplementary Table 1. After 14 days of culture, tumorospheres from each of five independent ER-positive, HER2-negative breast tumors were exposed for 72 h to conditioned medium from control-vector or Gal-9Δ5-overexpressing MCF-7 cells. For each donor, 96 tumorospheres per condition were pooled before RNA extraction, yielding five matched sample pairs. A representative micrograph of a tumorosphere at day 14 is shown in Fig. 4d.

### RNA sequencing and differential expression analysis

Total RNA was submitted to CeGaT GmbH (Tübingen, Germany) for library preparation and sequencing. RNA quality was assessed by fluorescence-based quantification and fragment-length analysis before library preparation. Libraries were generated from 100 ng of total RNA using the TruSeq Stranded mRNA Library Preparation Kit (Illumina) according to the manufacturer’s instructions and sequenced on a NovaSeq X Plus platform (Illumina). Sequencing quality was assessed using FastQC. Adapter sequences were removed using Skewer v0.2.2, and reads were aligned to the human reference genome GRCh38 using STAR v2.7.11b. Genes with at least 10 counts in at least two samples were retained. Differential expression was analyzed using DESeq226 on gene-level counts with donor identity and conditioned-medium treatment as covariates (design: ∼ patient + condition; control-conditioned samples as reference). Size-factor normalization and dispersion estimation were performed within DESeq2. Differential expression was assessed using the Wald test with Benjamini–Hochberg correction. The volcano plot displays DESeq2 log₂ fold changes against −log₁₀ nominal P values. Reference lines indicate log₂ fold change = 0 and P = 0.05. The ten genes with the largest positive and ten with the largest negative log₂ fold changes were labelled (Fig. 4f). Wald statistics from the Gal-9Δ5-conditioned versus matched CTRL comparison were subsequently used for pathway-enrichment analyses.

### Gene set enrichment analysis

Genes were ranked according to the Wald statistic from the paired Gal-9Δ5-conditioned versus control-conditioned tumorosphere comparison and analyzed by preranked gene set enrichment analysis (GSEA)27. Gene sets included MSigDB Hallmark28, Reactome, Gene Ontology Biological Process (GO:BP) and immunologic signature (ImmuneSigDB) collections, as indicated in Fig. 4g. Positive normalized enrichment scores (NES) indicated enrichment in Gal-9Δ5-conditioned tumorospheres. Gene sets with FDR < 0.05 were considered significant. Selected significant gene sets were grouped into interferon/inflammatory, neutrophil/myeloid, immunoregulatory and epithelial–mesenchymal transition (EMT)/remodeling categories for visualization. Dot size represents −log₁₀(FDR).

### Immune and stromal cell signature analysis

Immune and stromal signatures were estimated from the paired tumorosphere RNA-seq data using MCP-counter20. Scores were calculated for T cells, CD8 T cells, cytotoxic lymphocytes, B lineage, NK cells, monocytic lineage, myeloid dendritic cells, neutrophils, endothelial cells and fibroblasts. Scores were treated as population-specific expression-based abundance estimates rather than absolute cell counts or relative fractions. Baseline scores in control-conditioned tumorospheres were visualized as a heatmap (Fig. 4e); paired differences were evaluated across the five donors using two-sided paired t-tests. Benjamini–Hochberg adjustment was applied across the ten MCP-counter populations (Supplementary Fig. 4d). The neutrophil score was additionally assessed using an exact two-sided Wilcoxon signed-rank test (Fig. 4h). Immune-cell fractions were also estimated using CIBERSORTx29 with the LM22 signature matrix. The inferred regulatory T-cell (Treg) fraction was extracted for each sample and compared across the five matched donor pairs using a two-sided paired t-test and an exact two-sided Wilcoxon signed-rank test (Fig. 4h). Deconvolution was performed in relative mode with B-mode batch correction, quantile normalization enabled and 100 permutations.

### Statistical analysis

Statistical analyses were performed using GraphPad Prism and R. Data are presented as mean ± standard deviation (SD) unless otherwise indicated. Statistical tests, sample sizes, measures of variability and multiple-comparison procedures are specified in the corresponding figure legends. All tests were two-sided unless otherwise indicated. Statistical significance was defined as *P* < 0.05 or an adjusted *P* value < 0.05 where multiple-testing correction was applied. Technical replicates were not treated as independent biological observations

## Results

### *LGALS9Δ5* predominates *LGALS9* isoform landscape in breast cancer and increases after radiotherapy

To investigate the clinical relevance of *LGALS9* in breast cancer, we first examined its expression across 2 independent patient cohorts. Analysis of the TCGA-BRCA dataset revealed elevated *LGALS9* mRNA expression in breast tumors compared with normal tissues (Fig. 1a). Further analysis of the METABRIC cohort showed higher *LGALS9* expression in estrogen receptor (ER)-negative tumors than in ER-positive tumors (Fig. 1b). Stratification by molecular subtype or histological grades revealed the highest *LGALS9* expression in claudin-low tumors (Fig. 1c), and grade 3 tumors (Fig. d).

**Fig. 1.**
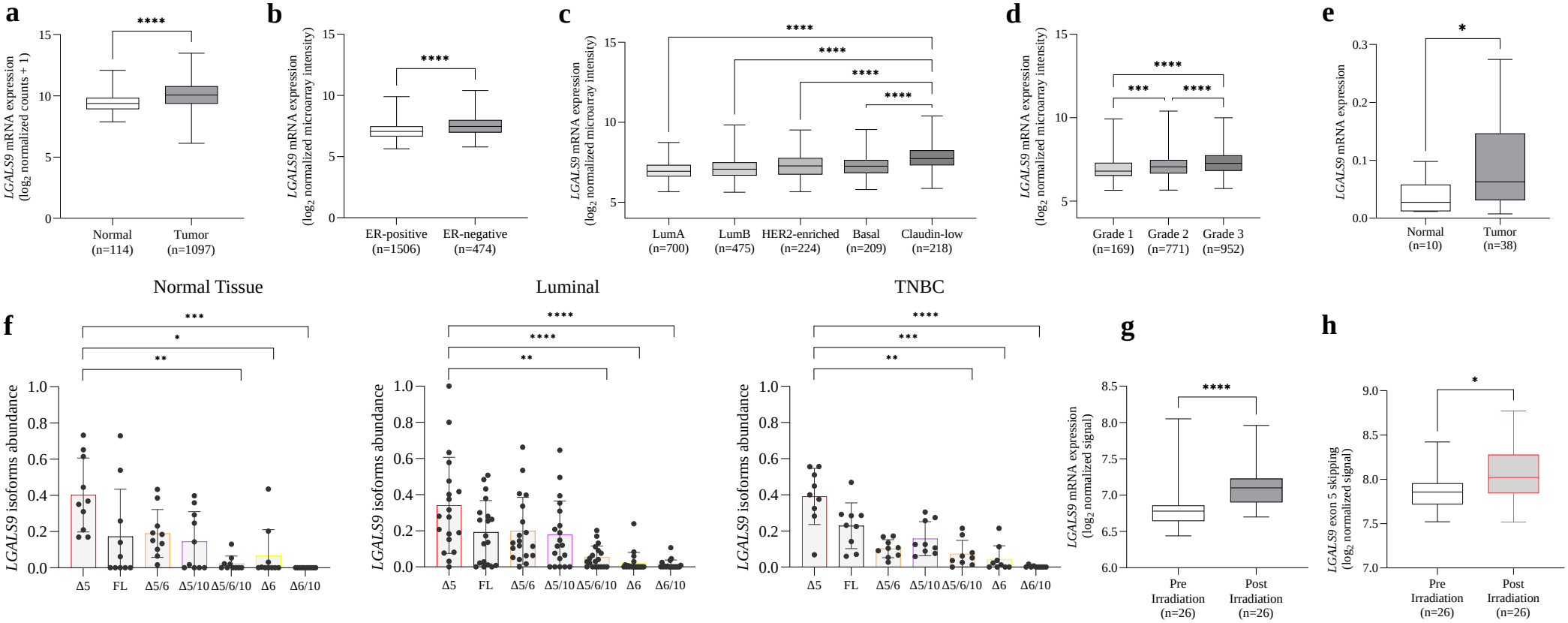
*LGALS9* expression is elevated in breast tumors, with predominance of the *LGALS9Δ5* isoform, and increases further following radiotherapy. **a,** *LGALS9* mRNA expression in normal breast tissues (n = 114) and breast tumors (n = 1,097) from The Cancer Genome Atlas breast invasive carcinoma (TCGA-BRCA) cohort; two-sided Mann–Whitney test. b, *LGALS9* mRNA expression in estrogen receptor (ER)-positive (n = 1506) and ER-negative (n = 474) tumors from the Molecular Taxonomy of Breast Cancer International Consortium (METABRIC) cohort; two-sided Mann–Whitney test. c, *LGALS9* expression in METABRIC subtypes: luminal A (n = 700), luminal B (n = 475), HER2-enriched (n = 224), basal-like (n = 209), and claudin-low (n = 218). d, *LGALS9* expression by histological grade: 1 (n = 169), 2 (n = 771), and 3 (n = 952). For **c** and **d,** Kruskal–Wallis tests with Dunn’s multiple-comparisons tests were used. **e,** Total *LGALS9* mRNA expression measured by reverse transcription quantitative PCR (RT-qPCR) in normal breast tissues (n = 10) and tumors (n = 38); two-sided Mann–Whitney test. **f,** Relative abundance of seven *LGALS9* isoforms in normal breast tissues (n = 10), luminal tumors (n = 19), and triple-negative breast cancer (TNBC; n = 9). Individual samples are shown as points. Friedman test with Dunn’s multiple-comparisons test compared *LGALS9* Δ5 with other isoforms within each group. **g,** Total *LGALS9* mRNA expression before and after radiotherapy in paired breast tumors (GSE65505; n = 26 pairs); two-sided Wilcoxon matched-pairs signed-rank test. **h,** Exon 5-skipping-associated signal in the same paired samples; two-sided Wilcoxon matched-pairs signed-rank test. Boxplots show the median (central line), interquartile range (box), and minimum and maximum values (whiskers). In f, bars represent mean ± standard deviation (SD). FL, full-length; Δ with exon numbers denotes isoforms lacking those exons. *P < 0.05, **P < 0.01, ***P < 0.001 and ****P < 0.0001.

Consistent with the bioinformatic analyses, RT-qPCR on formalin-fixed, paraffin-embedded (FFPE) samples confirmed increased total *LGALS9* expression in human breast tumors compared to normal tissues (Fig. 1e, Supplementary Fig. 1). Isoform-specific profiling identified seven *LGALS9* isoforms, among which *LGALS9Δ5*, lacking exon 5, was the predominant transcript across normal breast tissues, and breast cancer tissues (Fig. 1f). Together, these findings establish a robust association between *LGALS9* upregulation and aggressive clinicopathological features of breast cancer and position *LGALS9Δ5* as the predominant isoform.

We next investigated whether radiotherapy was associated with changes in *LGALS9Δ5* isoform expression. Bioinformatic analysis of paired breast tumor samples from GSE65505 dataset revealed increased total *LGALS9* expression after radiotherapy (Fig. 1g) and enhanced exon 5-skipping-associated signal (Fig. 1h). Together, these findings identify *LGALS9Δ5* as a major component of the *LGALS9* isoform landscape in breast cancer, both at baseline and in response to radiotherapy, providing a rationale to investigate its regulation and functional roles *in vitro* and *ex vivo*.

### *In vitro* irradiation of breast cancer cells amplifies *LGALS9Δ5*-dominant program restrained by miR-194-3p

We first confirmed the predominance of *LGALS9Δ5* isoform in MDA-MB-231 and MCF-7 cell lines before and 72 hours after a 10 Gy-irradiation (Fig. 2a). *LGALS9Δ5* mRNA levels increased by ∼7-fold in response to irradiation in both cell lines (Fig. 2b). Robust published evidence has linked the STING–type I interferon (IFN-I) pathway to Gal-9 expression in cancer cells, at both the mRNA and protein level (18). In agreement, we detected increased STING expression in MDA-MB-231 and MCF-7 cell lines after a 10 Gy irradiation (Supplementary Fig. 2a). However, we observed that *LGALS9* isoform translation was not similarly upregulated in both cell lines post-irradiation. Specifically, while Gal-9 protein isoforms, particularly Gal-9Δ5, were increased in MDA-MB-231 after irradiation, Gal-9 proteins remained barely detectable in MCF-7 cells (Fig. 2c). As a control, THP-1 monocytic cells, which naturally express abundant Gal-9 isoforms, were used to confidently identify full-length Gal-9 (∼39 kDa) and Gal-9Δ5 (∼34.5 kDa), alongside lower-molecular-weight cleavage fragments of Gal-9Δ5 as previously reported (Supplementary Fig. 2b).

**Fig. 2.**
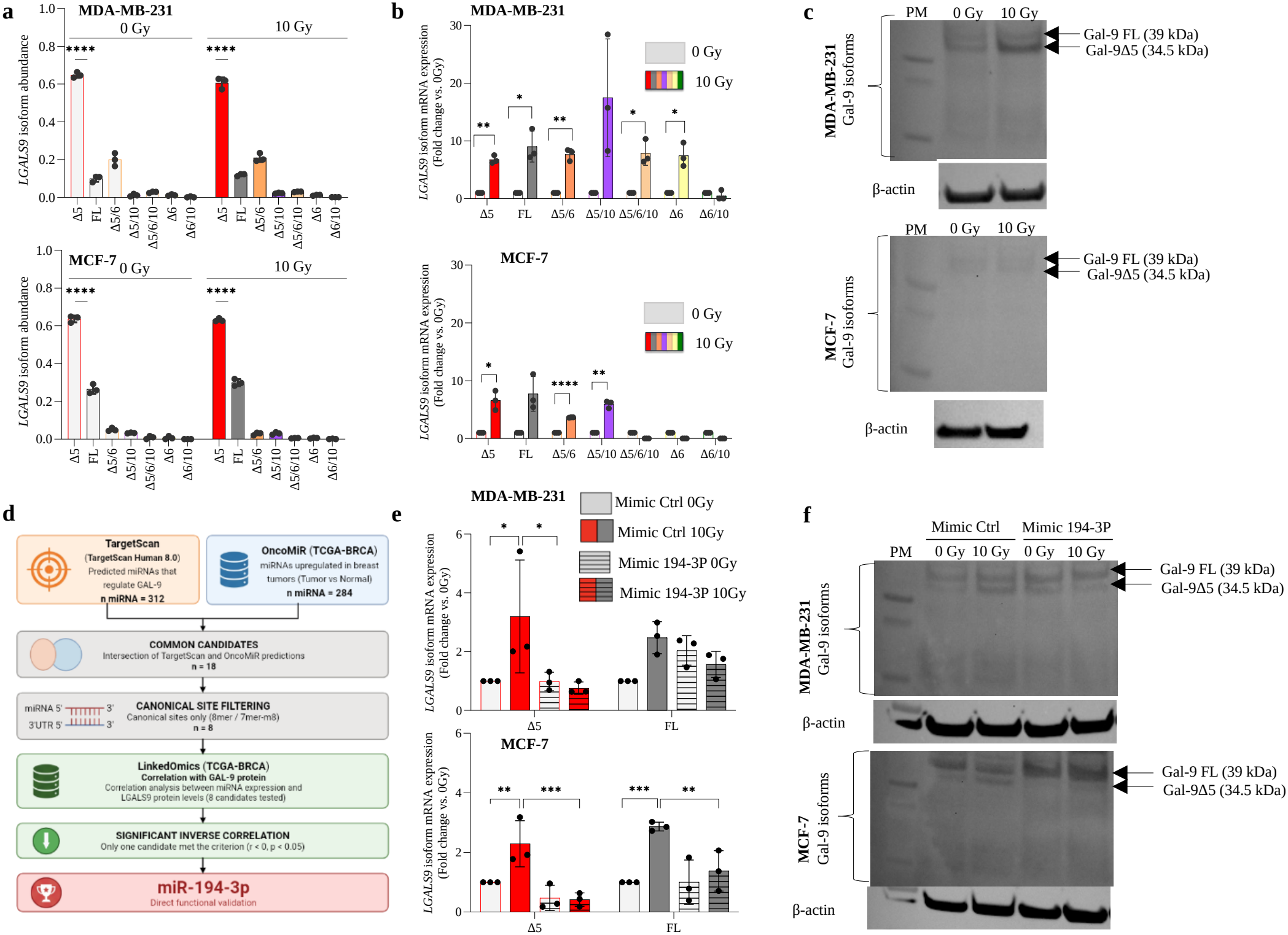
Irradiation induces *LGALS9Δ5* dominant response in breast cancer cells that is attenuated by miR-194-3p. **a,** Relative abundance of seven *LGALS9* isoforms in MDA-MB-231 and MCF-7 cells at 0 and 10 Gy; ordinary two-way ANOVA followed by Dunnett’s multiple-comparisons test comparing Δ5 with other isoforms. **b,** *LGALS9* isoform mRNA expression in MDA-MB-231 and MCF-7 cells 72 h after 0 or 10 Gy irradiation, measured by RT-qPCR and expressed as fold change relative to 0 Gy; two-sided one-sample t-tests against a theoretical mean of 1. **c,** Representative Gal-9 immunoblots in MDA-MB-231 or MCF-7 after 0 or 10 Gy, indicating full-length Gal-9 (FL; ∼39 kDa), Gal-9Δ5 (∼34.5 kDa); β-actin was used as a loading control. **d,** Integrative screening for putative *LGALS9*-regulatory microRNAs (miRNAs). TargetScanHuman 8.0 predicted 312 miRNAs, and OncomiR identified 284 miRNAs upregulated in The Cancer Genome atlas breast invasive carcinoma (TCGA-BRCA) tumors. Among 18 overlapping candidates, eight contained canonical 8mer or 7mer-m8 sites; miR-194-3p inversely correlated with Gal-9 protein abundance in LinkedOmics. **e,** *LGALS9* isoforms mRNA expression in MDA-MB-231(upper) and MCF-7 (lower) cells transfected with negative-control mimic (Mimic Ctrl) or miR-194-3p mimic and irradiated at 0 or 10 Gy. RT-qPCR was performed 72 h after irradiation; expression was normalized to the non-irradiated mimic controls. Statistical significance was assessed using ordinary two-way ANOVA followed by Tukey’s multiple-comparisons test. **f,** Gal-9 immunoblots in MDA-MB-231 (upper) and MCF-7 (lower) cell lysates under the conditions described in **e**; β-actin as a loading control. Data in a, b, and e are means ± standard deviations (SD) from three independent experiments (n = 3); dots represent individual experiments. *P < 0.05, **P < 0.01, ***P < 0.001 and ****P < 0.0001. FL, full-length; Δ with exon numbers denotes isoforms lacking those exons.

This discrepancy between *LGALS9* transcript and protein levels in breast cancer cells after irradiation suggested alternative epigenetic regulatory mechanisms. We therefore investigated the microRNA-mediated post-transcriptional regulation of *LGALS9* isoforms. An integrative screening strategy combining predicted *LGALS9*-targeting microRNAs with breast cancer-associated expression profiles identified 18 overlapping candidates, subsequently narrowed to eight microRNAs containing canonical seed-matching sites (Fig. 2d). Among these, miR-194-3p emerged as a candidate regulator based on its inverse association with Gal-9 protein abundance. Supporting this, both miR-194 precursor loci showed negative correlations with Gal-9 protein expression (Supplementary Fig. 2c), whereas six additional candidates showed no significant associations (Supplementary Fig. 2d). To functionally validate miR-194-3p, we transfected MDA-MB-231 and MCF-7 cells with a miR-194-3p mimic before irradiation. While irradiation induced a ∼2- to 3-fold increase in *LGALS9Δ5* expression under control-mimic conditions, miR-194-3p overexpression markedly attenuated this response in both cell lines, reducing *LGALS9Δ5* transcript levels to near or below baseline (Fig. 2e) and Gal-9Δ5 protein levels (Fig. 2f).

Together, these findings demonstrate that irradiation induces a *LGALS9Δ5*-dominant transcriptional response in breast cancer cell lines, but distinct protein-level outcomes are modulated by miR-194-3p.

### Gal-9Δ5 is essential for breast cancer cell survival and mediates resistance to ionizing irradiation

We first observed that, unlike MDA-MB-231 cells, which upregulate Gal-9 and specifically Gal-9Δ5 in response to 10 Gy irradiation, MCF-7 cells undergo rapid and massive cell death within the following days. These findings prompted us to examine whether Gal-9Δ5 contributes mechanistically to breast cancer cell survival. *LGALS9* silencing by siRNA interference in MDA-MB-231 cells efficiently reduced both basal and irradiation-induced Gal-9 gene and protein expression (Fig. 3a and Supplementary Fig. 3a). Gal-9 silencing which, above all, led to Gal-9Δ5 extinction, was associated with reduced MDA-MB-231 cell accumulation *in vitro* and increased cell death in comparison to negative-control siRNA transfected cells. After a 10 Gy irradiation, Gal-9Δ5-deficient cells further failed to expand in comparison to non-irradiated MDA-MB-231 (Fig. 3b, and Supplementary Fig. 3b). Together, these results demonstrate that Gal-9 and, in particular, the dominant Gal-9Δ5 isoform, support breast cancer cell viability both at baseline and following irradiation.

**Fig. 3.**
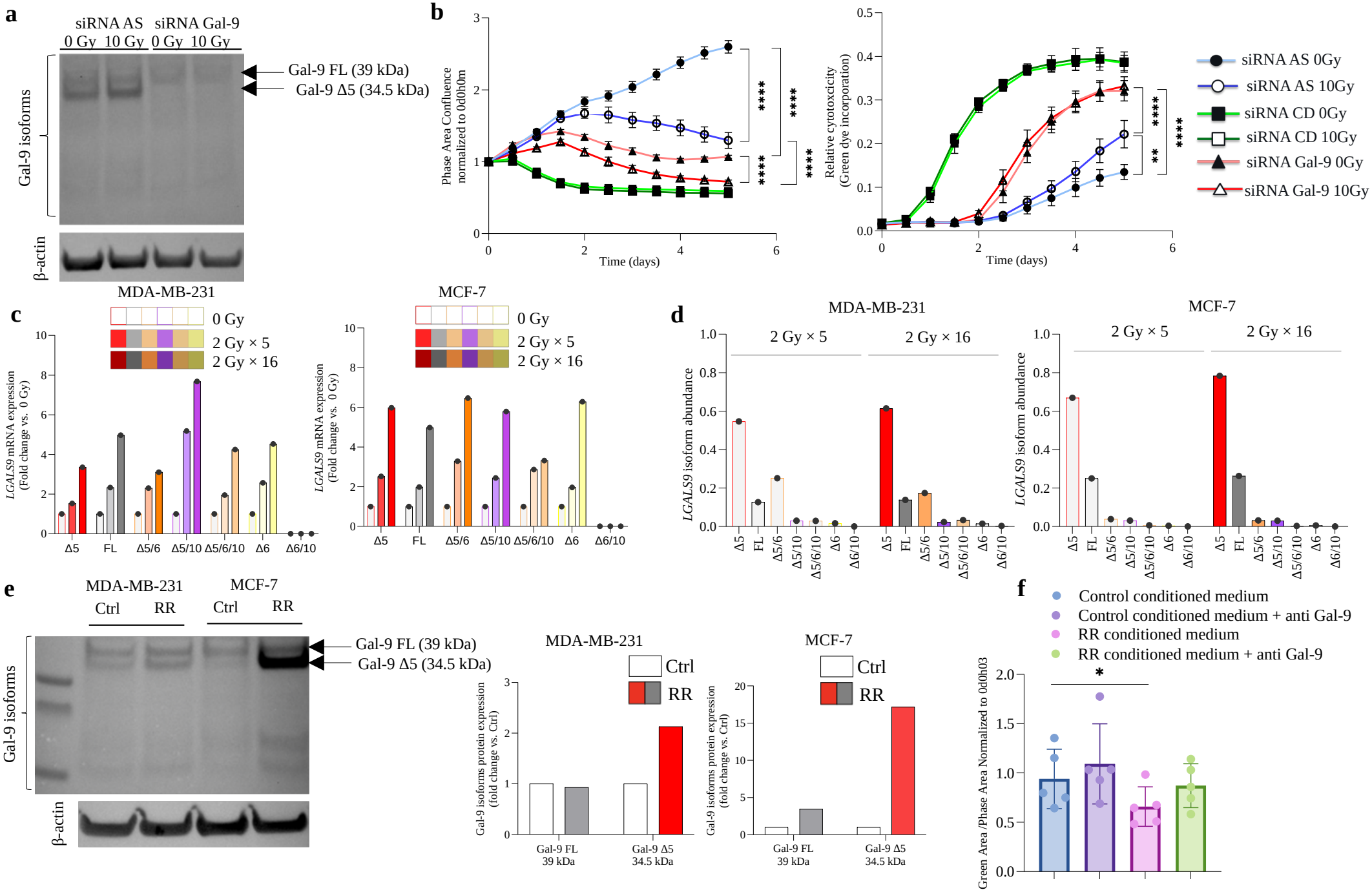
Gal-9 silencing compromises cell survival, whereas Gal-9Δ5 induction is associated with acquired radioresistance and promotes cell survival. **a,** Representative Gal-9 immunoblot in cells transfected with AllStars negative-control siRNA (siRNA AS) or *LGALS9*-targeting siRNA (siRNA Gal-9), with or without irradiation. Bands at the expected molecular masses of full-length (FL) Gal-9 (∼39 kDa) and Gal-9Δ5 (∼34.5 kDa) are indicated. β-actin was used as a loading control. **b**, Longitudinal IncuCyte measurements of phase-area confluence and relative cytotoxicity in cells transfected with siRNA AS, cell-death-positive-control siRNA (siRNA CD), or siRNA Gal-9 and exposed to 0 or 10 Gy. Phase-area confluence was normalized to day 0, and Cytotox Green dye incorporation was used to assess relative cytotoxicity. Data are means ± standard deviations (SD) from four independent experiments (n = 4). Statistical comparisons were performed on individual area-under-the-curve (AUC) values using ordinary two-way ANOVA followed by Tukey’s multiple-comparisons test. c, *LGALS9* isoform mRNA expression in MDA-MB-231 and MCF-7 cells during acquisition of radioresistance after fractionated irradiation (2 Gy × 5 and 2 Gy × 16), expressed as fold change relative to 0 Gy. **d,** Relative abundance of seven *LGALS9* isoforms in MDA-MB-231 and MCF-7 cells with irradiation. **e,** Representative Gal-9 immunoblot in parental control (Ctrl) and radioresistant (RR) MDA-MB-231 and MCF-7 cells. Bands corresponding to FL and Gal-9Δ5 are indicated; β-actin was used as a loading control. Right, descriptive densitometric analysis of the indicated bands, normalized to β-actin and expressed as fold change relative to the corresponding Ctrl condition. **f,** IncuCyte monitoring of parental MCF-7 cells exposed to conditioned medium from Ctrl or RR MCF-7 cells, with or without anti-Gal-9 antibody (1:1000). Cytotox Green area was normalized to phase area and to the corresponding value at day 0. Data are means ± SD from three independent experiments (n = 3). Statistical comparisons were performed on individual AUC values using ordinary two-way ANOVA followed by post hoc multiple-comparisons testing. *P < 0.05, **P < 0.01, ***P < 0.001 and ****P < 0.0001. FL, full-length; Δ with exon numbers denotes isoforms lacking those exons.

To determine whether upregulation of the predominant Gal-9Δ5 is associated with acquired resistance to ionizing radiation, we generated radioresistant (RR) MDA-MB-231 and MCF-7 sublines using a repeated fractionated irradiation regimen (Supplementary Fig. 3c). Across both models, total Gal-9 expression increased after 32 Gy cumulative irradiation (Supplementary Fig. 3d). Molecular profiling of RR cells revealed minimal global remodeling, as Raman spectroscopy showed similar spectral profiles between non-irradiated and RR cells, with only subtle biochemical differences detected by principal component analysis (Supplementary Fig. 3e, f), consistent with adaptation rather than transformation. Functionally, radioresistance acquisition was validated by reduced cell death and accelerated monolayer coverage following a single 10 Gy dose (Supplementary Fig. 3g).

Longitudinal analysis after 10 Gy or 32 Gy irradiation showed a progressive enrichment of alternative splice-variant transcripts, with *LGALS9Δ5* surpassing *full-length (FL)* transcript to represent ∼60 to 70% of total *LGALS9* transcripts (Fig. 3c, d). RR MCF-7 cells exhibited a markedly stronger induction of *LGALS9Δ5* expression than RR MDA-MB-231 cells did (Fig. 3c). In line with this, immunoblotting of established RR cells further showed Gal-9Δ5 protein enrichment up to 70% of total Gal-9 isoforms, in MCF-7 RR cells, with densitometric analysis indicating a ∼17-fold increase in the Gal-9Δ5-associated band relative to non-irradiated cells, versus a ∼2-fold increase in MDA-MB-231 RR cells (Fig. 3e). These data highlight a strong association between radioresistance and Gal-9Δ5 production, particularly in the initially radiosensitive MCF-7 model.

We then tested whether Gal-9, especially the Gal-9Δ5 isoform, confers survival advantages through paracrine signaling. To this end, naive MCF-7 cells were exposed to conditioned media from either RR MCF-7 cultures or non-irradiated controls, in the presence or absence of neutralizing Gal-9 antibodies. MCF-7 cells treated with RR-derived conditioned medium exhibited survival advantage compared to those exposed to Gal-9-depleted control medium (Fig. 3f). These findings pinpoint Gal-9, and notably Gal-9Δ5, as a soluble mediator of therapy resistance, highlighting a paracrine mechanism by which radioresistant tumor cells shield neighboring cells from irradiation-induced stress.

Collectively, these findings establish a mechanistic link between Gal-9Δ5 accumulation and both baseline tumor cell survival and acquired radioresistance. Moreover, they suggest that Gal-9Δ5 contributes to intercellular cross-talk within the tumor microenvironment, reinforcing the need to dissect its specific function in patient-derived breast cancer tumorospheres.

### Extracellular Gal-9Δ5 reprograms the breast cancer microenvironment by driving myeloid and immunoregulatory transcriptional programs

We next addressed the isoform-specific effects of Gal-9Δ5 independent of other radioresistance-associated changes, we generated MCF-7 cells stably overexpressing Gal-9Δ5. Isoform-specific RT-qPCR confirmed a strong increase in *LGALS9Δ5* mRNA, with minimal alterations in other *LGALS9* splice variants (Fig. 4a; Supplementary Fig. 4a–c). Immunoblotting confirmed robust expression and secretion of Gal-9Δ5 (∼34.5 kDa) by transfected MCF-7 cells (Fig. 4b), providing a useful tool to dissect the microenvironmental impact of soluble Gal-9Δ5 *ex vivo*. Thereafter, we exposed patient-derived luminal breast cancer tumorospheres (n=5) to conditioned media from control or Gal-9Δ5-overexpressing MCF-7 cells for 72 h, followed by paired RNA sequencing (Fig. 4c, d). Baseline MCP-counter assessments revealed inter-patient heterogeneity in immune and stromal signatures as previously shown (19) (Fig. 4e). Despite this variability, gene set enrichment analysis (GSEA) identified a coherent Gal-9Δ5-driven response, characterized by increased induction of *LGALS9* (Fig. 4f) and significant enrichment of (1) inflammatory and interferon signaling, (2) myeloid and myeloid-derived suppressor cell (MDSC)-associated pathways, (3) immunoregulatory modules (e.g., IL-10 axis, regulatory T-cell signatures), (4) epithelial–mesenchymal transition (EMT), and (5) TGF-β signaling (Fig. 4g). Neutrophil degranulation and Fcγ receptor-dependent phagocytosis emerged as top enriched processes, alongside interferon-γ response and IL-6–JAK–STAT3 signaling. These transcriptional shifts were consistent with a pro-tumor, immune-suppressive microenvironment, most likely sustained by a Gal-9-dependent positive feedback loop.

**Fig. 4.**
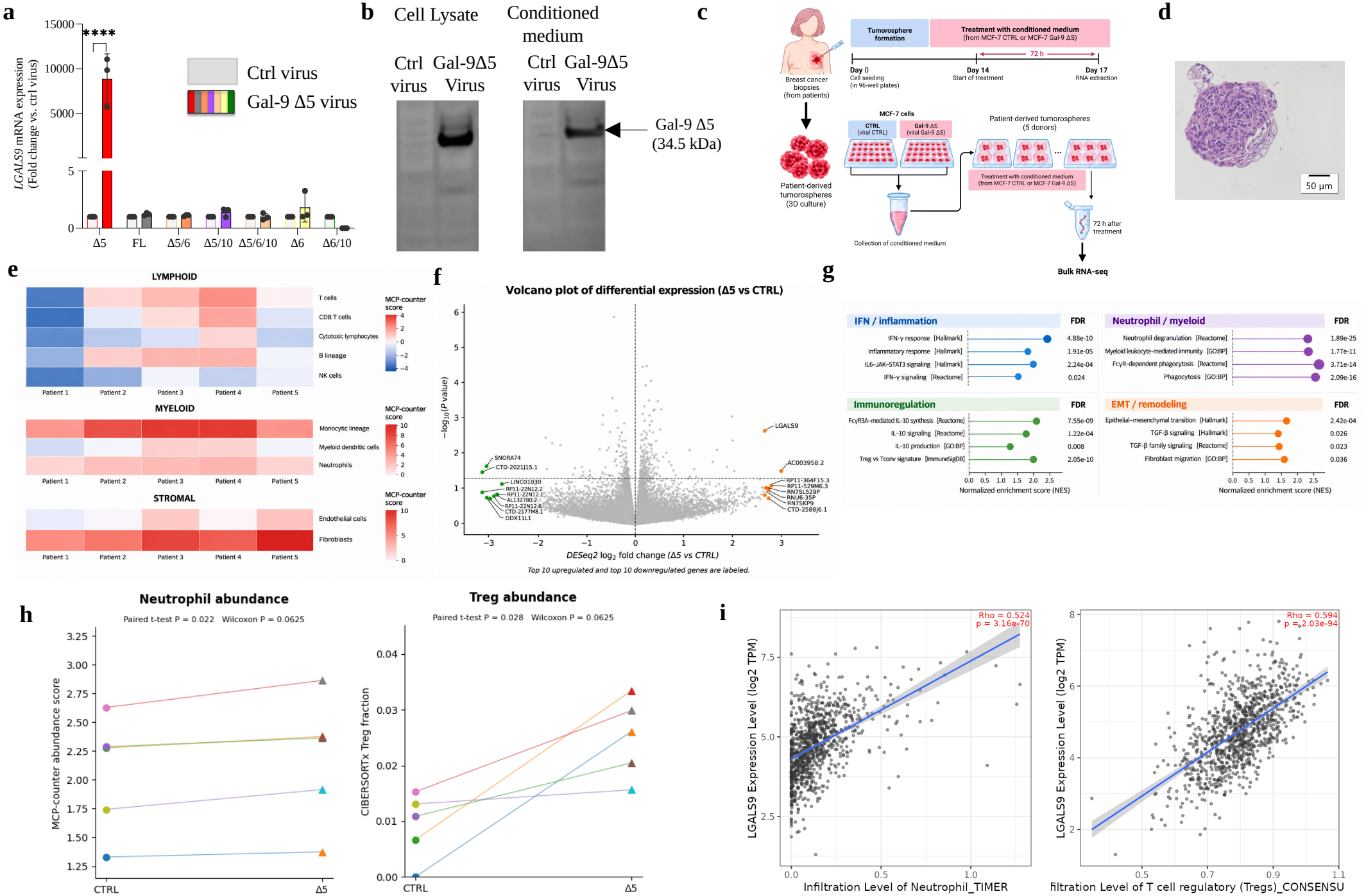
Conditioned medium from Gal-9Δ5-overexpressing breast cancer cells alters immune-related and mesenchymal transcriptional programs in patient-derived tumorospheres. **a,** Relative expression of seven *LGALS9* isoforms in MCF-7 cells stably transduced with control or Gal-9Δ5-expressing virus. Data are presented as mean ± standard deviation (SD) from three independent experiments (n = 3). Total expression was analyzed using a two-sided one-sample ratio t-test against a theoretical ratio of 1; isoforms were compared using ordinary two-way ANOVA followed by Šídák’s multiple-comparisons test. **b**, Representative anti-Gal-9 of cell lysates and conditioned media from these cells. **c**, Experimental design: tumorospheres established from five independent patient-derived breast tumors were cultured for 14 days, treated for 72 h with cell-free conditioned media from control or Gal-9Δ5-expressing MCF-7 cells, and analyzed by paired bulk RNA sequencing. **d**, representative microphotograph of a tumorosphere formation at day 14. **e**, MCP-counter abundance scores for lymphoid, myeloid and stromal cell signatures in control-conditioned tumorospheres (n = 5). Scores represent population-specific estimates, not cell fractions. **f**, Volcano plot of differential gene expression in Gal-9Δ5 versus CTRL tumorospheres (n = 5). DESeq2 log2 fold changes are plotted against −log10(P value). Dashed lines indicate log2FC = 0 and P = 0.05. The 10 genes with the largest positive and negative log2 fold changes are labeled. **g**, Selected gene sets enriched in Gal-9Δ5-conditioned versus control-conditioned tumorospheres by gene set enrichment analysis (GSEA), using genes ranked by the paired-comparison Wald statistic. Gene sets (false discovery rate, FDR < 0.05) encompass interferon/inflammatory, neutrophil/myeloid, immunoregulatory and epithelial–mesenchymal transition/remodeling programs. Positive normalized enrichment scores (NES) indicate enrichment following Gal-9 Δ5 conditioning; dot size represents −log10 (FDR). **h**, Paired neutrophil abundance scores (MCP-counter) and regulatory T-cell (Treg) fractions (CIBERSORTx LM22) in control- and Gal-9Δ5-conditioned tumorospheres (n = 5 matched models). Lines connect matched samples. Two-sided paired t-tests yielded P = 0.022 and P = 0.028, respectively; exact two-sided Wilcoxon signed-rank tests yielded P = 0.0625 for both comparisons. **i,** Correlations between *LGALS9* mRNA expression and inferred neutrophil infiltration (TIMER; Spearman ρ = 0.524, P = 3.16 × 10⁻⁷⁰) or Treg infiltration (consensus estimate; ρ = 0.594, P = 2.03 × 10⁻⁹⁴) in a breast cancer cohort. ***P < 0.001 and ****P < 0.0001. FL, full-length; Δ with exon numbers denotes isoforms lacking those exons.

To further explore these changes, we examined computationally inferred immune-associated signatures in paired tumorosphere (20,21). Gal-9Δ5-conditioned medium was associated with higher neutrophil-related MCP-counter scores and increased CIBERSORTx estimates of regulatory T-cell abundance, without changes in other immune cell populations (Fig. 4h and Supplementary Fig. 4d). Although these changes followed a largely consistent direction across patient-derived models, their statistical support was limited after accounting for the small sample size and multiple testing (Fig. 4h). Nevertheless, the directionality and consistency of these changes aligned with the GSEA results. To assess clinical relevance, we examined *LGALS9* expression in the TCGA-BRCA cohort. Total *LGALS9* mRNA levels positively correlated with inferred neutrophil infiltration (Spearman ρ = 0.524) and regulatory T-cell abundance (ρ = 0.594) (Fig. 4i), reinforcing the link between Gal-9 activity and immunosuppressive microenvironment remodeling. Together, these findings expand the role of Gal-9Δ5 beyond tumor-intrinsic survival and acquired radioresistance, demonstrating that extracellular Gal-9Δ5 reprograms the breast cancer microenvironment by driving myeloid dominance, immune suppression, and mesenchymal transition. They position Gal-9Δ5 as a mechanistic bridge between radiation-induced tumor adaptation and microenvironment-mediated immune evasion.

## Discussion

Radiotherapy is a cornerstone therapy for breast cancer, yet tumor response is heterogeneous and often limited by intrinsic or acquired resistance mechanisms (22,23). While radiation exerts direct cytotoxicity, its broader influence on tumor-intrinsic adaptations and immune reprogramming shapes disease progression and recurrence (23,24). Immune checkpoints have emerged as central orchestrators of this balance. They modulate tumor-immune crosstalk, influence antitumor immunity, and facilitate therapy evasion, contributing to both local and abscopal effects (24). Among these, Gal-9, a pleiotropic β-galactoside-binding lectin, has gained prominence for its dual roles in immune homeostasis, infectious disease, and inflammatory disorders (11,25,26). It functions as an immunosuppressive regulator, stabilizing regulatory T cells (Tregs) and inducing CD8+ T-cell apoptosis via interactions with TIM-3, CD44, and other glycoproteins (27,28). We and other have recently implicated Gal-9 in dictating radiotherapy responses: its expression is upregulated in residual triple-negative breast cancer (TNBC), and blocking Gal-9 enhances antitumor immunity in irradiated models (12,13). Furthermore, Gal-9 induction after chemoradiation has been described in solid tumors (29), and Song et al. (13) showed that radiation-induced Gal-9 production by host myeloid cells limits systemic antitumor immunity, suggesting a broad immunosuppressive role for Gal-9 beyond the tumor itself.

Despite these insights, critical questions persist. Prior research has primarily emphasized Gal-9’s roles in immune and endothelial cells, where its expression is robust (8,14,25). However, its functions within cancer cells—particularly under radiotherapy—remain understudied, in part due to weaker endogenous expression in tumor cells compared to reactive stromal compartments (11,13,14). By demonstrating that Gal-9 is induced in resistant cancer cells and contributes to local survival and paracrine signaling, our work advances the understanding of Gal-9 as an active player in tumor cell biology, rather than solely a stromal immune modulator.

To dissect this complexity, we focused on the diverse Gal-9 isoforms, whose differential functions could explain Gal-9’s paradoxical roles in tumorigenesis and immunity. Alternative splicing of *LGALS9* generates multiple variants, including the Gal-9Δ5 isoform (formerly Gal-9M), which lacks exon 5 and exhibits unique biochemical properties and tissue-specific expression patterns (14,16,30). By integrating isoform-specific analyses with clinical, *in vitro*, and *ex vivo* patient-derived tumorosphere models, we identify Gal-9Δ5 as the prevalent isoform in both normal and malignant breast tissues and demonstrate that its expression is selectively amplified by radiotherapy through exon 5-skipping. Notably, *LGALS9Δ5* transcripts increased ∼7-fold after irradiation, but only certain cell lines, particularly MDA-MB-231, accumulated detectable Gal-9Δ5 protein, implicating a layer of post-transcriptional control.

We demonstrate that miR-194-3p acts as a post-transcriptional brake on *LGALS9Δ5* expression. Its mimic attenuates both transcript and protein induction, linking microribonucleoprotein networks to Gal-9Δ5 regulation. Previous studies associate miR-194-3p with radiosensitivity and repression of NF-κB and PRC1-driven plasticity (31,32), but our work is the first to identify *LGALS9Δ5* as a functional target, extending this regulatory axis into tumor biology and radiation response. Genetic *LGALS9* silencing impaired cancer cell viability and reduced radioresistant expansion, while chronic irradiation of MCF-7 cells resulted in ∼17-fold enrichment of Gal-9Δ5 protein, paralleling the acquisition of a radioresistant phenotype. This suggests a feed-forward program in which irradiation not only selects for Gal-9Δ5-high cells but may also induce *LGALS9* splicing toward Gal-9Δ5, although definitive causal experiments remain.

Gal-9Δ5 is released into the microenvironment as a soluble mediator of therapy resistance. Conditioned media from radioresistant cells conferred a survival advantage to naïve cells, an effect reversed by Gal-9 neutralization. Our patient-derived tumorosphere model, which retains tumor, stromal, and immune components without exogenous reconstruction, revealed that Gal-9Δ5-rich secretomes induced inflammatory, IFN-γ, IL-6–JAK–STAT3, and EMT programs. These transcriptional shifts imply a shift toward a protumoral, immunosuppressive niche, featuring neutrophil-associated responses and inferred regulatory T-cell (Treg) accumulation. While these deconvolution signals suggest a Treg-sustaining axis, which is consistent with Gal-9–CD44–SMAD3–FOXP3 stabilization described by Wu et al. (8), they are limited by lack of spatial resolution and functional validation. Closed systems such as tumorospheres do not recapitulate immune cell recruitment, so increased inferred Treg abundance may reflect changes in transcriptional states rather than functional immunosuppression. Future studies integrating single-cell transcriptomics, immunofluorescence multiplexing, and functional Treg suppression assays are needed to verify causality.

Gal-9 isoform biology is not uniform across species or tissues. In murine models, for instance, a distinct intestinal-specific isoform incorporating a 31-amino-acid insertion within the linker region has been described (33), whereas human *LGALS9* generates multiple variants mapped to exons 5, 6, and 10 (14,16). Heusschen et al. showed that endothelial cells primarily express Gal-9Δ5, and that their activation reduces Gal-9Δ5 in favor of Gal-9FL and Δ5/6, highlighting context-dependent splicing control (12). Our data extend this paradigm to breast tissue, identifying Gal-9Δ5 as the dominant transcript and protein in both normal and malignant human samples. While murine 4T1 xenografts are valuable for testing Gal-9 blockade (12), cross-species differences in splicing and glycan-binding specificity, particularly between human and mouse CRD N-terminal domains, limit direct extrapolation of isoform roles. This underscores the critical importance of studying human tumor models such as tumorospheres, where species-specific splicing and immune context are preserved.

Gal-9 isoforms exhibit structural and functional specialization (14,16,30). Full-length Gal-9 (Gal-9FL) forms homodimers with avid multivalent glycan binding, whereas Gal-9Δ5, lacking exon 5, may adopt a more flexible conformation, altering ligand affinity and subcellular localization. Within cell lines, Gal-9Δ5 accumulated robustly in MDA-MB-231, which are inherently resistant to irradiation, while MCF-7, a radiosensitive line, showed profound ∼17-fold induction upon radioadaptation, perhaps reflecting adaptive compensation. Such phenotypic plasticity may allow tumor cells to modulate Gal-9’s immunosuppressive versus pro-survival functions in response to stress.

Our findings that *LGALS9* correlates with neutrophil infiltration and Treg abundance in large breast cancer cohorts underline the potential of Gal-9 as a biomarker of immunosuppressive microenvironments and therapy resistance. Longitudinal profiling of *LGALS9Δ5* and proteolytically cleaved forms in body fluids or tumor biopsies—before, during, and after radiotherapy—could refine patient stratification and inform combination strategies with checkpoint inhibitors or radiotherapy. Given the rising adoption of neoadjuvant radiotherapy in breast cancer (34), such biomarkers may help identify patients at risk of residual disease who would benefit from adjuvant anti-Gal-9 therapy. However, clinical translation demands isoform-sensitive assays, a challenge underscored by current reliance on pan-lectin detection. Developing quantitative RT-qPCR assays for exon junctions and isoform-specific antibodies will be essential next steps.

In closing, this study unveils Gal-9Δ5 as a radiation-responsive isoform that links tumor survival to immune deregulation, providing a mechanistic foundation for precision oncology in breast cancer radiotherapy. By resolving isoform complexity, it reframes Gal-9 as a dynamic regulator of tumor resilience, offering new avenues for targeted intervention in an era of precision medicine.

