## Supplementary Table 1 for "Galectin-9Δ5 links breast cancer radioresistance to immunosuppressive microenvironment"

### Supplementary Table 1 | Clinicopathological characteristics of breast tumors used to generate patient-derived tumorospheres

| Patient ID | Histological type | Pathological TNM | ER (%) | PR (%) | HER2 status | KI67 (%) |
| --- | --- | --- | --- | --- | --- | --- |
| Patiente 1 | Invasive breast carcinoma<br>of no special type (NST) | pT2 N0(i−) | 100 | <1 | 1+ (negative) | 14 |
| Patiente 2 | Invasive breast carcinoma<br>of no special type (NST) | pT2 N1a | 100 | 2 | 2+ (equivocal)<br>FISH not amplified | 17 |
| Patiente 3 | Invasive lobular carcinoma | pT4b N0(sn) | 70 | 90 | Negative | 30 |
| Patiente 4 | Invasive breast carcinoma<br>of no special type (NST) | pT2 pN1a (2/4)(sn) | 80 | 90 | Negative | 10 |
| Patiente 5 | Invasive breast carcinoma<br>of no special type (NST) | pT2 N0(i−)(sn) | 100 | 70 | Negative | 9 |

**ER**, estrogen receptor; **PR**, progesterone receptor; **HER2**, human epidermal growth factor receptor 2; **FISH**, fluorescence in situ hybridization; **NST**, no special type; **sn**, sentinel node. All breast tumor specimens were collected before systemic or locoregional treatment.
