## Supplementary Table 2 for "Galectin-9Δ5 links breast cancer radioresistance to immunosuppressive microenvironment"

### Supplementary Table 2 | Clinicopathological characteristics of FFPE breast tissue specimens used for *LGALS9* expression and isoform analyses

#### A. Non-tumoral breast tissues

| Patient ID | Tissue category | Tissue origin | Associated tumor subtype | Sexe | Age at surgery (years) |
| --- | --- | --- | --- | --- | --- |
| P02 | Non-tumoral | Tumor-adjacent breast tissue | Luminal A | F | 87 |
| P03 | Non-tumoral | Tumor-adjacent breast tissue | Luminal A | F | 55 |
| P04 | Non-tumoral | Tumor-adjacent breast tissue | Luminal A | F | 73 |
| P09 | Non-tumoral | Tumor-adjacent breast tissue | Luminal A | F | 74 |
| P12 | Non-tumoral | Tumor-adjacent breast tissue | Luminal B | F | 51 |
| P13 | Non-tumoral | Tumor-adjacent breast tissue | Luminal B | F | 60 |
| P15 | Non-tumoral | Tumor-adjacent breast tissue | Luminal B | F | 56 |
| P31 | Non-tumoral | Tumor-adjacent breast tissue | TNBC | F | 68 |
| P33 | Non-tumoral | Tumor-adjacent breast tissue | TNBC | F | 87 |

**FFPE,** formalin-fixed paraffin-embedded; **TNBC**, triple-negative breast cancer; **F**, female. Non-tumoral specimens were obtained from tumor-adjacent breast tissue. Associated tumor subtype refers to the molecular subtype of the corresponding breast carcinoma. All breast tumor specimens were collected before systemic or locoregional treatment. All listed specimens were included in the analysis of total *LGALS9* expression and relative *LGALS9* isoform abundance.

### Supplementary Table 2 | Clinicopathological characteristics of FFPE breast tissue specimens used for *LGALS9* expression and isoform analyses

#### B. Breast tumors

| | Patient information | | | Lesion characteristics | | | | | | | | | | | Immunohistochemistry | | | | |
|---|---|---|---|---|---|---|---|---|---|---|---|---|---|---|---|---|---|---|---|
| **Patient ID** | **Preopreative treatment** | **Sex** | **Age** | **Detailed histological diagnosis** | **Subtype** | **Diagnosis** | **T stage** | **N stage** | **M stage** | **SBR grade** | **Differentiation score** | **Nuclear atypia score** | **Mitotic score** | **Tumor cell content (%)** | **ER (%)** | **PR (%)** | **Ki67 (%)** | **HER2** | **Other characteristics** |
| P01 | NO | F | 65 | Mixed invasive carcinoma, NST (ductal) and cribriform | Luminal A | A7B2 | 1c | 0 | x | 2 | 2 | 2 | 2 | 70 | 100 | 95 | 10 | 0 | ND |
| P02 | NO | F | 87 | Invasive breast carcinoma of no special type (NST) | Luminal A | A7B2 | 1c(m) | 0 | X | 1 | 2 | 2 | 1 | 80 | 100 | 50 | 1 | 0 | ND |
| P03 | NO | F | 55 | Invasive lobular carcinoma | Luminal A | A7B1 | 2 | 1mi | x | 2 | 3 | 2 | 1 | 30 | 90 | 90 | 1 | 0 | E-cadhérine - |
| P04 | NO | F | 73 | Invasive lobular carcinoma | Luminal A | A7B1 | 1c(m) | 0 | x | 2 | 3 | 2 | 1 | 30 | 95 | 70 | 1 | 0 | E-cadhérine - |
| P06 | NO | F | 58 | Invasive tubular carcinoma | Luminal A | A7F0 | 1c | 0 | x | 1 | 1 | 2 | 1 | 50 | 100 | 100 | 2 | 0 | ND |
| P07 | NO | F | 42 | Invasive breast carcinoma of no special type (NST) | Luminal A | A5B2,A7B2 | 3 | 1a | x | 2 | 2 | 3 | 1 | 10 | 90 | 90 | 1 | 0 | ND |
| P08 | NO | F | 50 | Angioinvasive invasive breast carcinoma of no special type (NST) | Luminal A | A7B2 | 2 | 1a | x | 1 | 2 | 2 | 1 | 30 | 100 | 30 | 5 | 0 | ND |
| P09 | NO | F | 74 | Invasive ductal carcinoma, NST | Luminal A | A7B2 | 1c | 0 | x | 2 | 2 | 3 | 1 | 60 | 90 | 80 | 10 | 0 | ND |
| P10 | NO | F | 76 | Non-angioinvasive invasive breast carcinoma of no special type (NST) | Luminal A | A7B2 | 1c | 0 | x | 2 | 3 | 3 | 1 | 70 | 100 | 30 | 5 | 0 | ND |
| P11 | NO | F | 55 | Bifocal mixed invasive carcinoma (50% micropapillary and 50% NST) | Luminal B | A7B2 | 1c(m) | 0 | x | 2 | 3 | 2 | 2 | 60 | 100 | 1 | 20 | 1 | ND |
| P12 | NO | F | 51 | Invasive ductal carcinoma, NST | Luminal B | A7B2 | 1c | 0 | x | 3 | 3 | 3 | 3 | 70 | 100 | 10 | 50 | 1 | Calponine - |
| P13 | NO | F | 60 | Invasive ductal carcinoma, NST | Luminal B | A7B2 | 1c | 0 | x | 3 | 2 | 3 | 3 | 70 | 100 | 10 | 25 | 1 | ND |
| P14 | NO | F | 64 | Invasive breast carcinoma of no special type (NST) / ductal carcinoma | Luminal B | A7B2 | 1c | 0 | x | 2 | 3 | 3 | 1 | 90 | 100 | 0 | 30 | 2 | ND |
| P15 | NO | F | 56 | Invasive breast carcinoma of no special type (NST) / ductal carcinoma | Luminal B | A7B2 | 2 | 0 | x | 3 | 3 | 3 | 2 | 90 | 90 | 5 | 20 | 1 | ND |
| P16 | NO | F | 55 | Invasive cribriform adenocarcinoma with a large intraductal carcinoma component | Luminal B | A5B2 | 1c | 0 | x | 1 | 1 | 2 | 1 | 60 | 100 | 0 | 25 | 2 | P63 + |
| P17 | NO | F | 46 | Multinodular invasive breast carcinoma of no special type (NST) | Luminal B | A7B2 | 2 | 1 | x | 3 | 3 | 3 | 3 | 70 | 90 | 5 | 70 | 3 | ND |
| P18 | NO | F | 78 | Multinodular invasive mucinous carcinoma with neuroendocrine differentiation | Luminal B | A7M4 | 2 | 0 | x | 2 | 3 | 2 | 2 | 70 | 100 | 0 | 20 | 0 | ND |
| P19 | NO | F | 50 | Invasive carcinoma | Luminal B | A7B2 | 2 | 2 | x | 3 | 3 | 3 | 2 | 80 | 80 | 5 | 20 | 3 | E-cadhérine + |
| P20 | NO | F | 57 | Invasive breast carcinoma of no special type (NST) / ductal carcinom | TNBC | A7B2 | 1c | 0 | x | 3 | 3 | 3 | 2 | 60 | 95 | 1 | 60 | 2 | Calponine +<br>Cytokératine + |

### Supplementary Table 2 | Clinicopathological characteristics of FFPE breast tissue specimens used for *LGALS9* expression and isoform analyses

#### B. Breast tumors

| | Patient information | | | Lesion characteristics | | | | | | | | | | | Immunohistochemistry | | | | |
|---|---|---|---|---|---|---|---|---|---|---|---|---|---|---|---|---|---|---|---|
| **Patient ID** | **Preopreative treatment** | **Sex** | **Age** | **Detailed histological diagnosis** | **Subtype** | **Diagnosis** | **T stage** | **N stage** | **M stage** | **SBR grade** | **Differentiation score** | **Nuclear atypia score** | **Mitotic score** | **Tumor cell content (%)** | **ER (%)** | **PR (%)** | **Ki67 (%)** | **HER2** | **Other characteristics** |
| P21 | NO | F | 68 | ntermediate-grade ductal carcinoma in situ with necrosis | HER2+ | A5B2 | is | 0 | x | - | - | - | - | 0 | 0 | 80 | 3 | - | p63 +<br>Calponine + |
| P22 | NO | F | 52 | High-grade ductal carcinoma in situ | HER2+ | A7A0 | X | X | X | - | - | - | - | 0 | 0 | <10 | 3 | - | ND |
| P23 | NO | F | 59 | Invasive adenosquamous metaplastic breast carcinoma | HER2+ | A7V2 | 2 | 0 | x | 3 | 3 | 3 | 3 | 0 | 0 | 50 | 2 | Amplification | p40 +<br>RA - |
| P24 | NO | F | 53 | Invasive breast carcinoma of no special type (NST) | HER2+ | A5B2 | 1A | 0 | x | 2 | 3 | 3 | 1 | 0 | 0 | 15 | 3 | - | ND |
| P25 | NO | F | 42 | Invasive ductal adenocarcinoma, not otherwise specified (NOS), | HER2+ | A7B2 | 1c | 1a | x | 2 | 2 | 3 | 2 | 0 | 0 | 25 | 3 | - | ND |
| P26 | NO | F | 64 | Invasive ductal carcinoma | HER2+ | A7B2 | 2 | 0 | x | 3 | 3 | 3 | 2 | 0 | 0 | 25 | 3 | - | ND |
| P27 | NO | F | 50 | Invasive ductal carcinoma, NST, with extensive peritumoral lymphangitic carcinomatosis | HER2+ | A7B2 | 2 | 1a | x | 3 | 3 | 3 | 3 | 0 | 0 | 60 | 3 | - | ND |
| P28 | NO | F | 47 | Invasive ductal adenocarcinoma, not otherwise specified (NOS) | HER2+ | A7B2 | 1c | 1a | x | 3 | 3 | 3 | 3 | 0 | 0 | 90 | 3 | - | ND |
| P29 | NO | F | 68 | Invasive ductal carcinoma | HER2+ | A7B2 | 1c | x | x | 2 | 3 | 3 | 3 | 0 | 0 | 74 | 3 | - | ND |
| P30 | NO | F | 49 | Invasive carcinoma with apocrine features | HER2+ | S7E3,A7B2 | 2 | 1a | x | 3 | 3 | 3 | 3 | 0 | 0 | 40 | 3 | - | AE1/AE3 - |
| P31 | NO | F | 68 | Invasive breast carcinoma of no special type (NST) | TNBC | A7B2 | 1c | 0 | x | 3 | 3 | 3 | 3 | 15 | 0 | 0 | 70 | 0 | Calponine - |
| P32 | NO | F | 52 | Invasive breast carcinoma of no special type (NST) | TNBC | A7B2,A5B2 | 2 | 0 | x | 3 | 3 | 3 | 3 | 60 | 0 | 0 | 70 | 0 | Calponine -<br>PD-L1 : 100 |
| P33 | NO | F | 87 | Invasive ductal adenocarcinoma | TNBC | A7B2 | 2 | 1a | x | 3 | 3 | 3 | 3 | 70 | 0 | 0 | 80 | 0 | ND |
| P34 | NO | F | 72 | Metaplastic carcinoma | TNBC | A7W0 | 3 | x | x | 3 | 3 | 3 | 2 | 50 | 5 | 0 | 30 | 0 | Cytokératine +<br>EGFR +<br>P63 + |
| P35 | NO | F | 81 | Invasive ductal adenocarcinoma with apocrine differentiation | TNBC | A7B2 | 2 | 0 | x | 2 | 2 | 3 | 2 | 60 | 0 | 0 | 40 | 0 | GCFGP-15 + |
| P36 | NO | F | 71 | Invasive ductal adenocarcinoma | TNBC | A7B2 | 1c | 0 | x | 3 | 3 | 3 | 3 | 60 | 0 | 0 | 80 | 0 | ND |
| P37 | NO | F | 86 | Invasive ductal carcinoma, NST | TNBC | A7B2 | 1c | 0 | x | 3 | 3 | 3 | 3 | 80 | 0 | 0 | 40 | 0 | ND |
| P39 | NO | F | 75 | Invasive breast carcinoma of no special type (NST) with apocrine differentiation | TNBC | S7E3 | 1c | 0 | x | 3 | 3 | 3 | 1 | 50 | 0 | 0 | 1 | 0 | E-Cadérine -<br>RA : 100% |
| 40 | NO | F | 63 | Invasive breast carcinoma of no special type (NST) | TNBC | A7B2 | 1c | 1a | x | 3 | 3 | 3 | 3 | 50 | 0 | 0 | 50 | 0 | ND |

**F**, female; **HER2**, human epidermal growth factor receptor 2; **NST**, no special type; **NOS**, not otherwise specified; **SBR**, Scarff–Bloom–Richardson; **TNBC**, triple-negative breast cancer. All patients were female and had received no preoperative treatment. Tumor cell content represents the estimated percentage of tumor cells within the analyzed FFPE specimen. “**x**” indicates information not available or not assessed, whereas “**–**” indicates not applicable. Diagnosis codes correspond to the institutional pathology classification used at Institut Godinot. All eligible specimens were included in the tissue-level analyses of total *LGALS9* expression and/or relative *LGALS9* isoform abundance, as indicated in the corresponding analyses.
