## Supplementary Table 3 for "Galectin-9Δ5 links breast cancer radioresistance to immunosuppressive microenvironment"

### Supplementary Table 3 | siRNAs used for *LGALS9* silencing

| Target | siRNA | Catalog number | Target sequence (5′–3′) |
| --- | --- | --- | --- |
| LGALS9 | Hs_LGALS9_7 | SI03188409 | CCGCAACACCCAGATCGACAA |
| LGALS9 | Hs_LGALS9_9 | SI05259066 | GACTTCCTAGTGGGTGTGAAA |
| LGALS9 | Hs_LGALS9_10 | SI04274032 | AACAGCCAAGTTGCTT |
| LGALS9 | Hs_LGALS9_11 | SI04949623 | TGTTTCTATTTCTTTGTTAA |

All siRNAs were obtained from Qiagen and used as a pooled mixture at a final total siRNA concentration of 50 nM for LGALS9 silencing.
