## Supplementary Table 4 for "Galectin-9Δ5 links breast cancer radioresistance to immunosuppressive microenvironment"

### Supplementary Table 4 | Lentiviral constructs used to generate stable Galectin-9 Δ5-expressing MCF-7 cells

| Construct | Vector ID | Promoter | Insert | Tag | Selection marker | Reporter | Supplier |
| --- | --- | --- | --- | --- | --- | --- | --- |
| Empty vector control | VB260105-1863gge | CMV | ORF stuffer | — | Puromycin | EGFP | VectorBuilder |
| LGALS9Δ5 overexpression vector | VB251224-1139atd | CMV | Human LGALS9Δ5 | HA | Puromycin | EGFP | VectorBuilder |
