## Supplementary Table 5 for "Galectin-9Δ5 links breast cancer radioresistance to immunosuppressive microenvironment"

### Supplementary Table 5 | Primer sequences used for RT–qPCR analysis of total *LGALS9* and splice isoforms

| Gene | Forward primer (5′–3′) | Reverse primer (5′–3′) |
| --- | --- | --- |
| *LGALS9* total | GGACGGACTTCAGATCACTGT | CCATCTTCAAACCGAGGGTTG |
| LGALS9 FL | GCAGACAAAAACCTCCCG | CCCAGAGCACAGGTTGATG |
| LGALS9 Δ5 | ATCAGCTTCCAGCCTCCC | CCCAGAGCACAGGTTGATG |
| LGALS9 Δ5/6 | CTACATCAGCTTCCAGACCCA | CCCAGAGCACAGGTTGATG |
| LGALS9 Δ5/10 | ATCAGCTTCCAGCCTCCC | TTCACACAAGATCCACACCTCT |
| LGALS9 Δ5/6/10 | CTACATCAGCTTCCAGACCCA | TTCACACAAGATCCACACCTCT |
| LGALS9 Δ6 | GCAGACAAAAAACCCAGACA | CCCAGAGCACAGGTTGATG |
| LGALS9 Δ6/10 | GCAGACAAAAAACCCAGACA | TTCACACAAGATCCACACCTCT |
| GAPDH | GTCTCCTCTGACTTCAACAGCG | ACCACCCTGTTGCTGTAGCCAA |
