## Supplementary Table 6 for "Galectin-9Δ5 links breast cancer radioresistance to immunosuppressive microenvironment"

### Supplementary Table 6 | Primary and secondary antibodies used for western blotting

| Target | Clone | Supplier | Catalog number | Dilution |
| --- | --- | --- | --- | --- |
| Galectin-9 | D9R4A | Cell Signaling Technology | 54330S | 1:1000 |
| HA-tag | C29F4 | Cell Signaling Technology | 3724 | 1:1000 |
| β-actin | 13E5 | Cell Signaling Technology | 4970S | 1:1000 |
| Anti-rabbit IgG-HRP | – | Cell Signaling Technology | 7074S | 1:3000 |
| Galectin-9 | 9S2-1 | Sigma-Aldrich | MABT834 | 1:1000 |
