## Supplementary figures and images for "Galectin-9Δ5 links breast cancer radioresistance to immunosuppressive microenvironment"

### Supplementary Figure 1

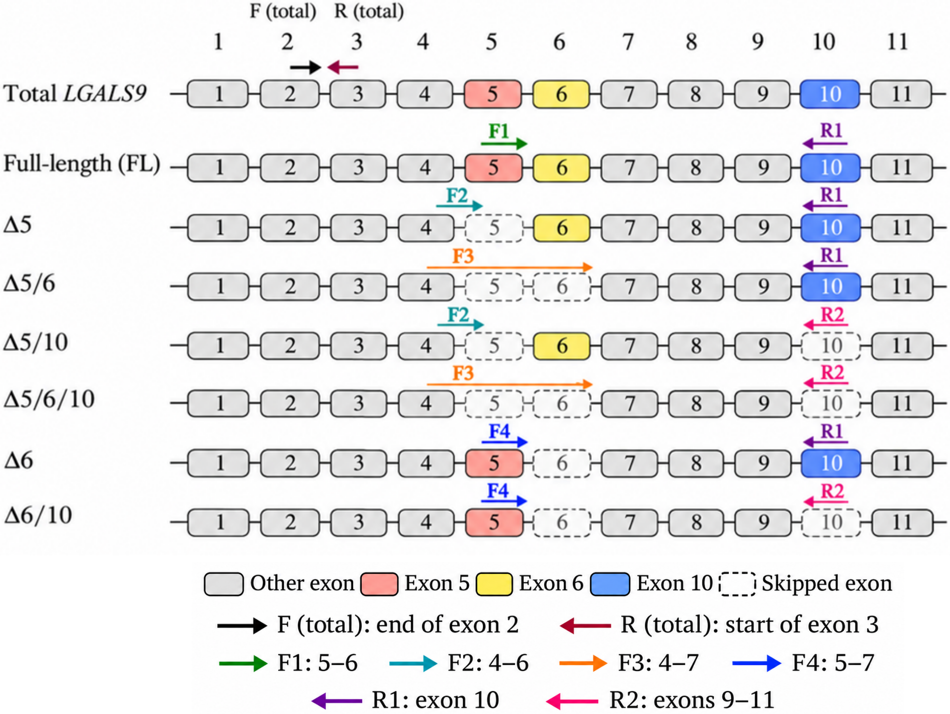

F (total)
R (total)
1 2 3 4 5 6 7 8 9 10 11
Total *LGALS9*
1 2 3 4 5 6 7 8 9 10 11
F1
R1
Full-length (FL)
1 2 3 4 5 6 7 8 9 10 11
F2
R1
Δ5
1 2 3 4 5 6 7 8 9 10 11
F3
R1
Δ5/6
1 2 3 4 5 6 7 8 9 10 11
F2
R2
Δ5/10
1 2 3 4 5 6 7 8 9 10 11
F3
R2
Δ5/6/10
1 2 3 4 5 6 7 8 9 10 11
F4
R1
Δ6
1 2 3 4 5 6 7 8 9 10 11
F4
R2
Δ6/10
1 2 3 4 5 6 7 8 9 10 11
Other exon
Exon 5
Exon 6
Exon 10
Skipped exon
F (total): end of exon 2
R (total): start of exon 3
F1: 5–6
F2: 4–6
F3: 4–7
F4: 5–7
R1: exon 10
R2: exons 9–11

### Supplementary Figure 2

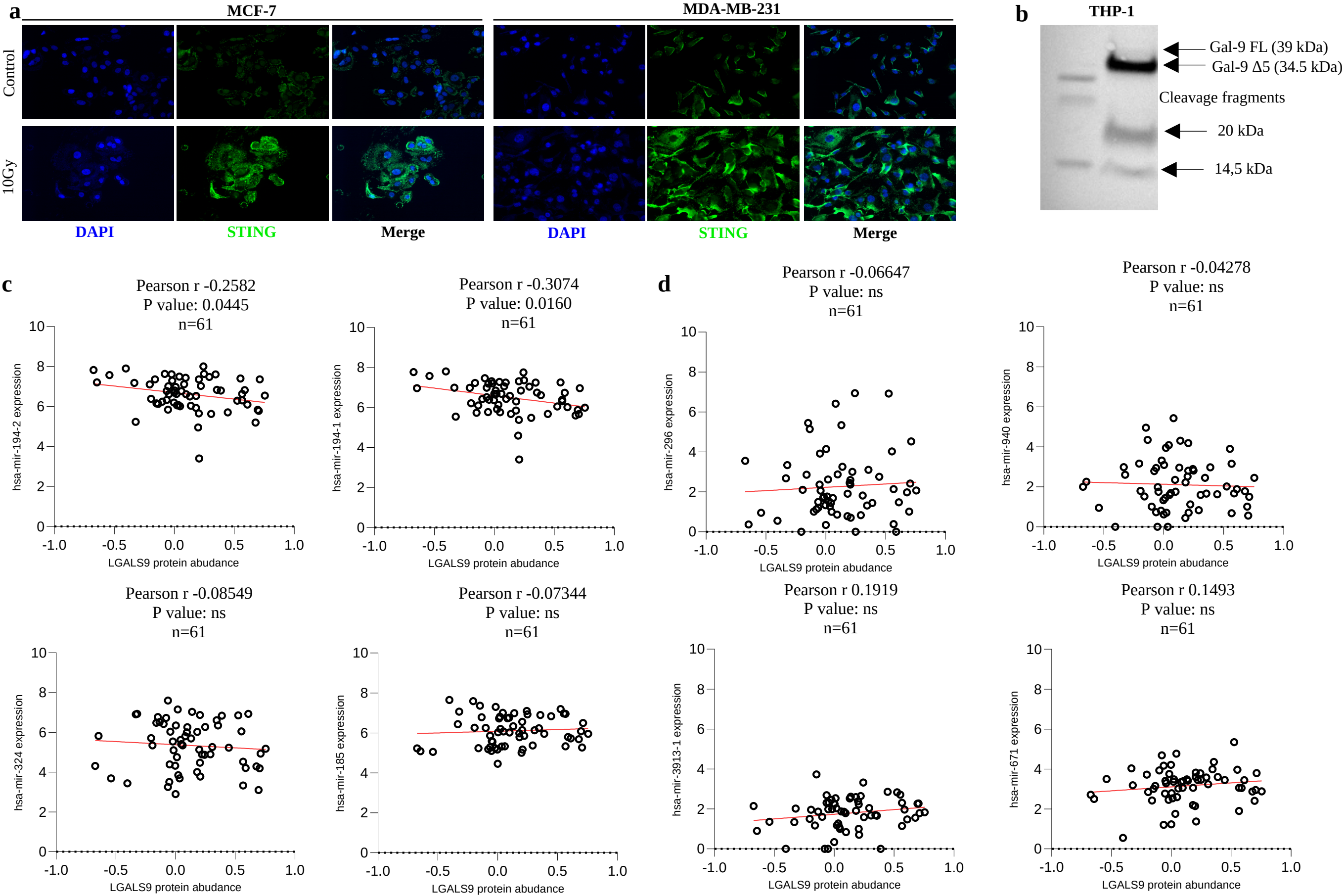

a
MCF-7
MDA-MB-231
Control
10Gy
DAPI
STING
Merge
DAPI
STING
Merge
b
THP-1
Gal-9 FL (39 kDa)
Gal-9 Δ5 (34.5 kDa)
Cleavage fragments
20 kDa
14,5 kDa
c
Pearson r -0.2582
P value: 0.0445
n=61
hsa-mir-194-2 expression
0 2 4 6 8 10
-1.0 -0.5 0.0 0.5 1.0
LGALS9 protein abudance
Pearson r -0.3074
P value: 0.0160
n=61
hsa-mir-194-1 expression
0 2 4 6 8 10
-1.0 -0.5 0.0 0.5 1.0
LGALS9 protein abudance
Pearson r -0.08549
P value: ns
n=61
hsa-mir-324 expression
0 2 4 6 8 10
-1.0 -0.5 0.0 0.5 1.0
LGALS9 protein abudance
Pearson r -0.07344
P value: ns
n=61
hsa-mir-185 expression
0 2 4 6 8 10
-1.0 -0.5 0.0 0.5 1.0
LGALS9 protein abudance
d
Pearson r -0.06647
P value: ns
n=61
hsa-mir-296 expression
0 2 4 6 8 10
-1.0 -0.5 0.0 0.5 1.0
LGALS9 protein abudance
Pearson r -0.04278
P value: ns
n=61
hsa-mir-940 expression
0 2 4 6 8 10
-1.0 -0.5 0.0 0.5 1.0
LGALS9 protein abudance
Pearson r 0.1919
P value: ns
n=61
hsa-mir-3913-1 expression
0 2 4 6 8 10
-1.0 -0.5 0.0 0.5 1.0
LGALS9 protein abudance
Pearson r 0.1493
P value: ns
n=61
hsa-mir-671 expression
0 2 4 6 8 10
-1.0 -0.5 0.0 0.5 1.0
LGALS9 protein abundance

### Supplementary Figure 3

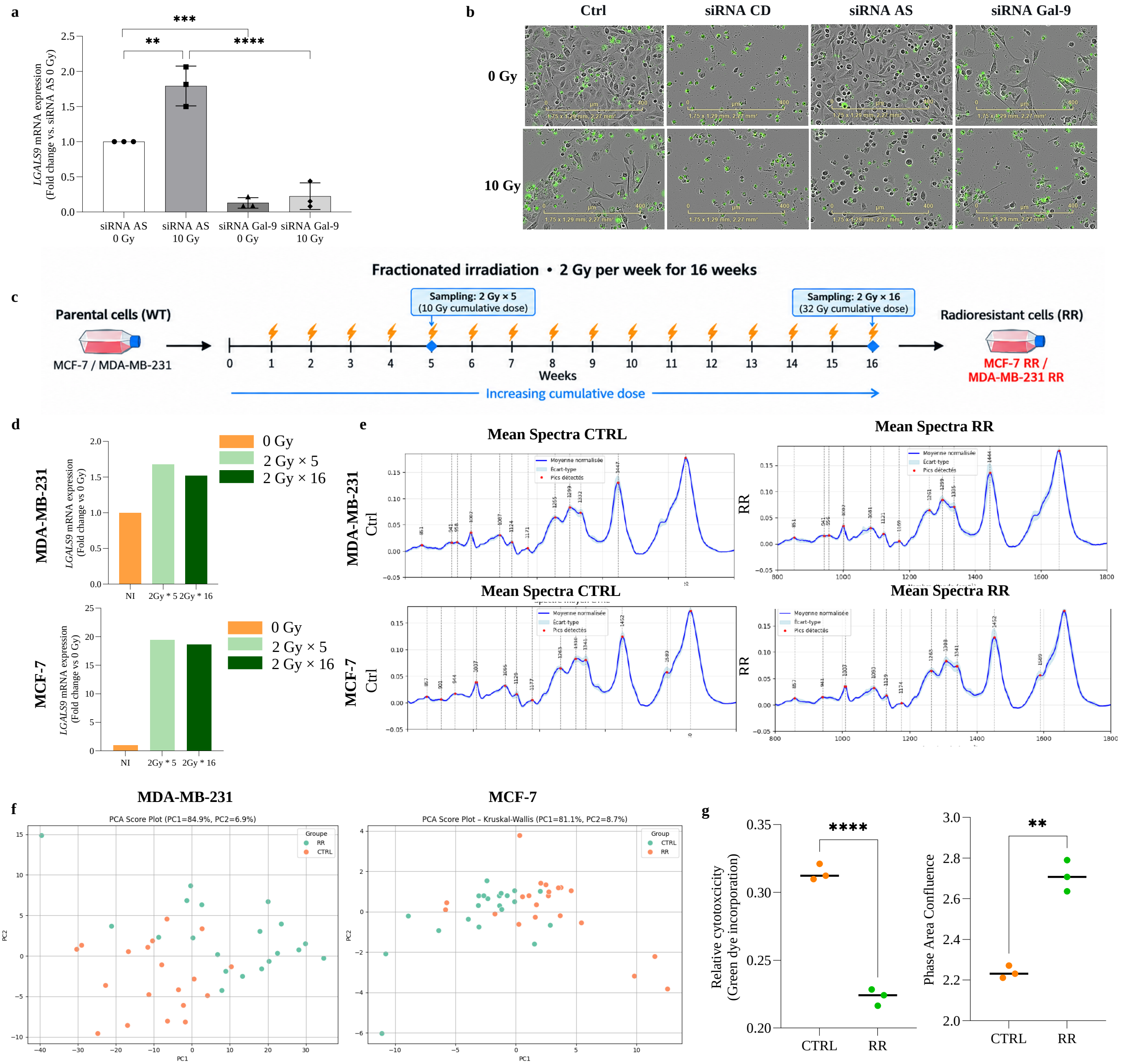

a
*LGALS9* mRNA expression
(Fold change vs. siRNA AS 0 Gy)
0.0 0.5 1.0 1.5 2.0 2.5
***
**
****
siRNA AS 0 Gy
siRNA AS 10 Gy
siRNA Gal-9 0 Gy
siRNA Gal-9 10 Gy
b
Ctrl
siRNA CD
siRNA AS
siRNA Gal-9
0 Gy
10 Gy
0 µm 400
1,75 x 1,29 mm, 2,27 mm²
0 µm 400
1,75 x 1,29 mm, 2,27 mm²
0 µm 400
1,75 x 1,29 mm, 2,27 mm²
0 µm 400
1,75 x 1,29 mm, 2,27 mm²
0 µm 400
1,75 x 1,29 mm, 2,27 mm²
0 µm 400
1,75 x 1,29 mm, 2,27 mm²
0 µm 400
1,75 x 1,29 mm, 2,27 mm²
0 µm 400
1,75 x 1,29 mm, 2,27 mm²
c
Fractionated irradiation • 2 Gy per week for 16 weeks
Parental cells (WT)
MCF-7 / MDA-MB-231
Sampling: 2 Gy × 5
(10 Gy cumulative dose)
Sampling: 2 Gy × 16
(32 Gy cumulative dose)
0 1 2 3 4 5 6 7 8 9 10 11 12 13 14 15 16
Weeks
Increasing cumulative dose
Radioresistant cells (RR)
MCF-7 RR /
MDA-MB-231 RR
d
MDA-MB-231
*LGALS9* mRNA expression
(Fold change vs 0 Gy)
0.0 0.5 1.0 1.5 2.0
NI
2Gy * 5
2Gy * 16
0 Gy
2 Gy × 5
2 Gy × 16
MCF-7
*LGALS9* mRNA expression
(Fold change vs 0 Gy)
0 5 10 15 20 25
NI
2Gy * 5
2Gy * 16
0 Gy
2 Gy × 5
2 Gy × 16
e
MDA-MB-231
Mean Spectra CTRL
Ctrl
−0.05 0.00 0.05 0.10 0.15
Moyenne normalisée
Écart-type
Pics détectés
851 941 958 1002 1087 1124 1171 1255 1299 1332 1447
Mean Spectra RR
RR
−0.05 0.00 0.05 0.10 0.15
Moyenne normalisée
Écart-type
Pics détectés
851 941 956 1002 1081 1121 1169 1261 1299 1335 1444
800 1000 1200 1400 1600 1800
MCF-7
Mean Spectra CTRL
Ctrl
−0.05 0.00 0.05 0.10 0.15
Moyenne normalisée
Écart-type
Pics détectés
857 901 944 1007 1095 1129 1177 1263 1310 1341 1452 1589
Mean Spectra RR
RR
−0.05 0.00 0.05 0.10 0.15
Moyenne normalisée
Écart-type
Pics détectés
857 941 1007 1093 1129 1174 1263 1308 1341 1452 1589
800 1000 1200 1400 1600 1800
f
MDA-MB-231
PCA Score Plot (PC1=84.9%, PC2=6.9%)
Groupe
RR
CTRL
PC2
−10 −5 0 5 10 15
PC1
−40 −30 −20 −10 0 10 20 30
MCF-7
PCA Score Plot – Kruskal-Wallis (PC1=81.1%, PC2=8.7%)
Group
CTRL
RR
PC2
−6 −4 −2 0 2 4
PC1
−10 −5 0 5 10
g
Relative cytotoxcicity
(Green dye incorporation)
0.20 0.25 0.30 0.35
****
CTRL
RR
Phase Area Confluence
2.0 2.2 2.4 2.6 2.8 3.0
**
CTRL
RR

### Supplementary Figure 4

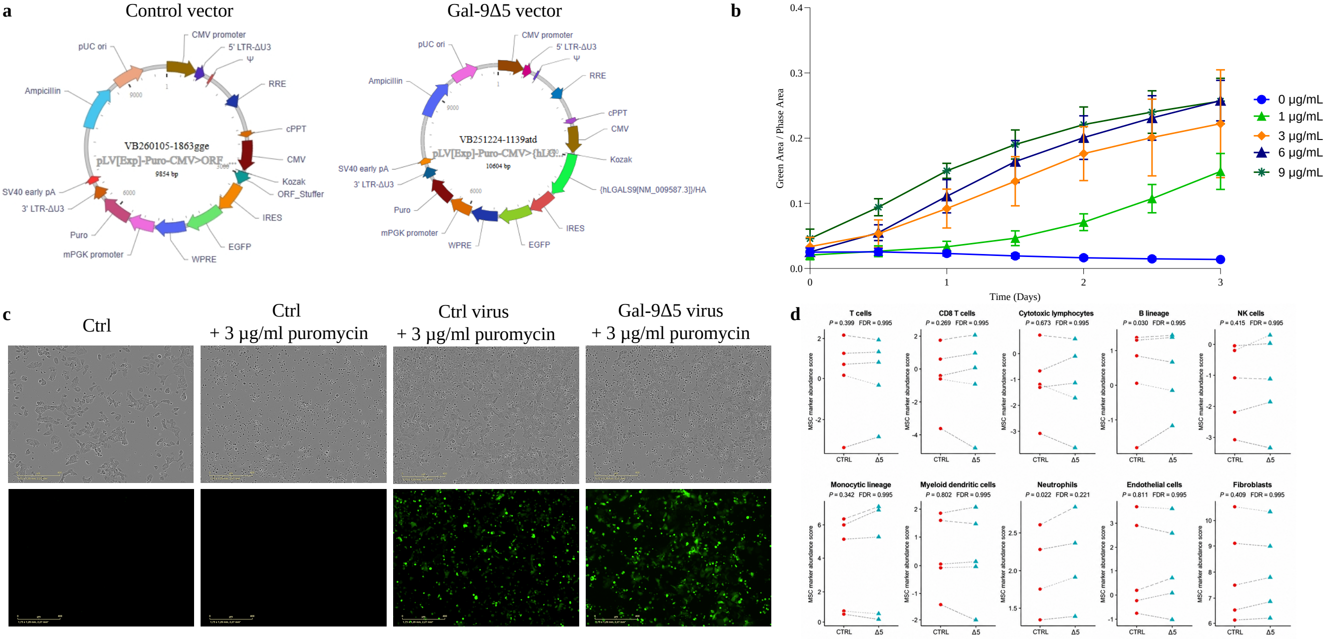

a
Control vector
CMV promoter
5' LTR-ΔU3
Ψ
RRE
cPPT
CMV
Kozak
ORF_Stuffer
IRES
EGFP
WPRE
mPGK promoter
Puro
3' LTR-ΔU3
SV40 early pA
Ampicillin
pUC ori
1
3000
6000
9000
VB260105-1863gge
pLV[Exp]-Puro-CMV>ORF_...
9854 bp
Gal-9Δ5 vector
CMV promoter
5' LTR-ΔU3
Ψ
RRE
cPPT
CMV
Kozak
{hLGALS9[NM_009587.3]}/HA
IRES
EGFP
WPRE
mPGK promoter
Puro
3' LTR-ΔU3
SV40 early pA
Ampicillin
pUC ori
1
3000
6000
9000
VB251224-1139atd
pLV[Exp]-Puro-CMV>{hLG...
10604 bp
b
Green Area / Phase Area
0.4
0.3
0.2
0.1
0.0
0 1 2 3
Time (Days)
0 µg/mL
1 µg/mL
3 µg/mL
6 µg/mL
9 µg/mL
c
Ctrl
Ctrl + 3 µg/ml puromycin
Ctrl virus + 3 µg/ml puromycin
Gal-9Δ5 virus + 3 µg/ml puromycin
0 µm 400
1,75 x 1,29 mm, 2,27 mm²
0 µm 400
1,75 x 1,29 mm, 2,27 mm²
0 µm 400
1,75 x 1,29 mm, 2,27 mm²
0 µm 400
1,75 x 1,29 mm, 2,27 mm²
d
T cells
P = 0.399 FDR = 0.995
MSC marker abundance score
2 0 -2
CTRL Δ5
CD8 T cells
P = 0.269 FDR = 0.995
MSC marker abundance score
2 0 -2 -4
CTRL Δ5
Cytotoxic lymphocytes
P = 0.673 FDR = 0.995
MSC marker abundance score
0 -1 -2 -3
CTRL Δ5
B lineage
P = 0.030 FDR = 0.995
MSC marker abundance score
1 0 -1
CTRL Δ5
NK cells
P = 0.415 FDR = 0.995
MSC marker abundance score
0 -1 -2 -3
CTRL Δ5
Monocytic lineage
P = 0.342 FDR = 0.995
MSC marker abundance score
6 4 2 0
CTRL Δ5
Myeloid dendritic cells
P = 0.802 FDR = 0.995
MSC marker abundance score
2 1 0 -1 -2
CTRL Δ5
Neutrophils
P = 0.022 FDR = 0.221
MSC marker abundance score
2.5 2.0 1.5
CTRL Δ5
Endothelial cells
P = 0.811 FDR = 0.995
MSC marker abundance score
3 2 1 0 -1
CTRL Δ5
Fibroblasts
P = 0.409 FDR = 0.995
MSC marker abundance score
10 9 8 7 6
CTRL Δ5
